# Unsupervised Neuronal Matching with Spontaneous Neuronal Activity

**DOI:** 10.64898/2026.12.07.771768

**Authors:** Shunsuke Kamiya, Taiga Mitamura, Muneki Ikeda, Masafumi Oizumi

## Abstract

To understand commonalities or differences across different neural systems, aligning similarly functioning neurons across the different neural systems, known as neuronal matching, is a crucial challenge in neuroscience. Two major strategies for this are (i) image-based approaches, where neurons are matched through visual inspection by experts, (ii) stimulus-based approaches, which match neurons based on the similarity of their activity in response to identical external stimuli. Both methods, however, have shortcomings, the former not applicable to the neurons without anatomical stereotypy, and the latter being experimentally laborious and possibly yielding matching that may not generalize well due to the limited range of neural representations evoked by specific stimuli. Therefore, leveraging highly accessible data with a broader representational space, such as spontaneous neural activity, could provide a more generalizable matching approach. However, the primary technical difficulty of aligning spontaneous activity across different brains is the lack of clear, alignable time points. To resolve this difficulty, we propose a novel neuronal matching framework that relies entirely on spontaneous activity by utilizing the internal relational structures among neurons. Our method is based on Gromov-Wasserstein optimal transport (GWOT), which is an unsupervised alignment method that efficiently searches for the optimal mapping between relational structures without relying on external labels. In our applications, GWOT tries to find the optimal mapping between neurons in different brains based on the similarity of their firing relationships across multiple time delays. To test its efficacy, we applied this framework to calcium imaging time-series data of spontaneous neural activity in the nematode *Caenorhabditis elegans*, taking advantage of the species’ well-documented neuronal identities. When evaluated against pre-identified labels across pairs of individuals, our framework outperformed a naïve matching method. Furthermore, when compared to existing automated neuronal identification methods, our approach achieved a top-5 identification accuracy comparable to models that rely on physical neuronal locations. This demonstrates the efficacy of a novel, unsupervised, activity-based alignment approach for neural recordings where explicit temporal alignment is impossible.

## 1 Introduction

Neuroscience has advanced our understanding of the brain largely through comparative studies, specifically by identifying common or distinct features across different neural systems. A crucial preliminary step in this comparative process is to align, or *match*, neurons that function similarly across different brains. Matching neurons provides a precise understanding of how corresponding neurons behave in different systems, which helps in detecting individual differences [1, 2] or disease abnormalities [3]. Furthermore, matching is necessary for controlling neural systems via direct neuronal stimulation, such as optogenetics [4], because finding corresponding neurons enables the reproduction of functionally equivalent activity patterns across different systems [5, 6]. With the rapid development of experimental techniques that allow for spatially and temporally precise measurement [7] and control of neurons [4, 8, 9], developing robust neuronal matching frameworks has evolved from a matter of purely theoretical importance into a problem of immense practical significance in neuroscience.

Existing neuronal matching methods can be divided into two major approaches: those that use image-based information without neural activity (Fig. 1(a)) and those that rely on neural activity (Fig. 1(b,c)).

**Figure 1:**
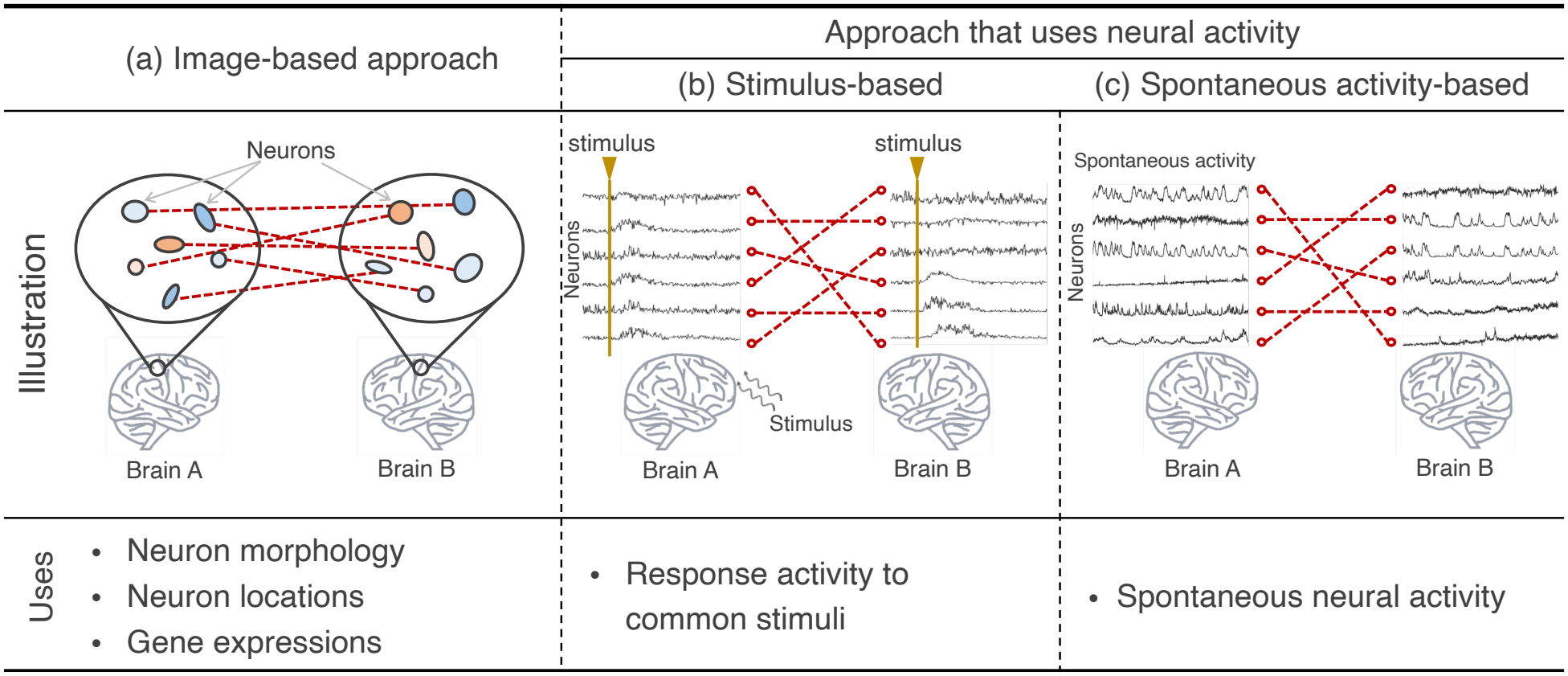
Neuronal matching of neural systems. Existing approaches fall into two categories: image-based (a) and activity-based (b, c). **(a)** Image-based approach: neurons are matched using morphology, physical location, and gene-expression markers, without using neural activity. **(b)** Activity-based approach using shared stimuli: neurons are matched by the similarity of their responses to identical external stimuli. **(c)** Activity-based approach using spontaneous activity (this work): in the absence of external stimuli or alignable reference time points, neurons are matched by their internal relationship structure to the rest of the neural population.

In the image-based approach, matching is performed based on similarities in neuronal morphology, physical locations, and gene expression patterns visualized via fluorescent markers [10]. Despite achieving success in neuronal matching for *Caenorhabditis elegans* roundworms [11, 12, 13, 14, 15, 16, 17, 18] and *Drosophila* fruit flies [19, 20, 21], this approach is generally limited to animals exhibiting high stereotypy across individuals; in other words, animals whose neuronal anatomy, lineage, and number remain almost identical from one individual to the next. Consequently, this approach is not easily applicable to mammals such as mice or humans, where neuronal structures tend to be less stereotypical and more complex. Furthermore, neuronal identity determined by anatomy or lineage does not always equate to neuronal function [22, 23, 24, 25], even though many neurons do exhibit consistent functional roles [26].

The alternative approach aligns neurons based on the similarity of their neural activities. The most common strategy within this paradigm employs shared stimuli (Fig. 1(b)), matching neurons according to the similarity of their responses to identical sensory inputs [27, 28, 29, 30]. Despite its effectiveness, this strategy requires configuring specific experimental environments to deliver these common stimuli, making the process both laborious and time-consuming. Furthermore, because this matching relies on a finite set of stimulus responses, it captures only a narrow fraction of the broader neural representational space [31], potentially yielding alignments that generalize poorly to novel stimuli.

Compared to data obtained using tightly controlled stimuli, spontaneous activity offers a more accessible resource that potentially covers a wider range of neural dynamics (Fig. 1(c)). Spontaneous neural activity is defined as the brain’s intrinsic activity in the absence of explicit behavioral tasks or external sensory stimulation. Utilizing this spontaneous activity for neuronal matching could serve as a complementary approach, providing valuable relational information beyond what stimulus-based methods can capture. To date, however, there appears to be no established framework for neuronal matching based solely on spontaneous activity, likely due to the inherent lack of clear, alignable reference time points across different recordings.

In this work, we propose a novel neuronal matching framework that relies entirely on spontaneous neural activity (Fig. 1(c)). Instead of aligning specific time points, we align neurons based on their relational characteristics to the rest of the neural population over the entire recording period. Specifically, we operate under the working hypothesis that a neuron *x* in brain *A* is functionally analogous to a neuron *y* in brain *B* if the functional relationship between *x* and the other neurons in *A* mirrors the relationship between *y* and the other neurons in *B*. While the efficacy of this assumption remains unproven, we empirically validate its practical utility by quantifying these intra-brain neuronal relationships through the (dis)similarity of their spontaneous activity patterns.

To achieve effective matching relying solely on the internal relational structures of neurons, we utilized Gromov-Wasserstein optimal transport (GWOT) [32], an unsupervised alignment method that aims to find the optimal mapping to preserve distance structures between systems as closely as possible. While the simplest method for quantifying the similarity of neural activity patterns is to calculate correlations within a single time window, we extended this framework to incorporate time-delayed dissimilarity structures among neurons. We named this extension Gromov-Wasserstein optimal transport with multiple distance matrices (GWOT-MD). We introduced this extension because time-delay structures in neural signals have been shown to characterize spontaneous activity [33], implying that accounting for these temporal dynamics could yield better matching results.

To test the efficacy of our proposed framework, we applied GWOT-MD to the spontaneous neural activity of *C. elegans*, taking advantage of its highly stereotyped nervous system and well-documented neuronal identities to evaluate our unsupervised matching approach. Relying on experimental evidence that neurons of the same identity possess relatively consistent functions across individuals [26, 34, 35], we investigated how well our matching results coincided with the predetermined neuronal identities provided in the datasets [36, 26, 37]. We found that for pairwise matching between individuals, GWOT-MD achieved higher matching ratios than a naïve method based on upcrossing counts, and that incorporating time-delay information further improved these matching ratios. To compare our performance with previous studies [11, 36, 13, 14], we also examined our ability to estimate neuron identity by matching a single individual against multiple reference individuals. This estimated accuracy proved to be comparable with methods relying on physical neuronal locations, demonstrating that our framework can effectively help specify neuronal identities in *C. elegans*. These findings provide the first empirical evidence that an unsupervised alignment strategy based exclusively on the similarity structures of firing patterns is viable. This suggests the approach can extend to extracting functional correspondence of neurons across diverse neural systems, particularly when explicit temporal alignment is unattainable.

## 2 Matching Framework Using Spontaneous Neural Activity

### 2.1 Principles of Our Approach for Neuronal Matching

In this study, our main goal is to match functionally similar neurons using only spontaneous neural activity. Spontaneous activity is defined as the neural activity in the absence of external sensory input or specific tasks. It is, therefore, most accessible, which saves experimentalists’ cost and allows us to take data in abundance. Spontaneous activity is also known as ranging in broad representational spaces [31], thus matching with spontaneous activity might generalize better than stimulus-based results.

Despite its potential benefit, there seems no study of neuronal matching using spontaneous neural activity. This is apparently due to the difficulties that one faces in using spontaneous activity for matching purposes. Spontaneous activity does not have reference time points with which time series from different individuals are aligned, such as stimulus onsets, making it difficult to specify which parts of the signals should be compared. Thus, we must find another way than aligning time points to match neurons with spontaneous data.

We now present our principle of neuronal matching using spontaneous neural activity. Since it is practically difficult to align time points, we take a different path. Our basic idea is grounded in the *relationship structure* that the neuron population makes. That is, we assume that neuron *x* in the brain *A* is functionally equivalent to neuron *y* in the brain *B* when the relationship between *x* and other neurons in *A* is equivalent to that between *y* and other neurons in *B*. This assumption is built upon the fact that there is a certain degree of commonality in the relational structures of neurons across individuals of the same species [34, 35].

We quantified the relationship of neurons by the dissimilarity of spontaneous activity. As the dissimilarity measure, we adopted the cosine distance *d*_cos_, one of the most frequent choices, between time series:

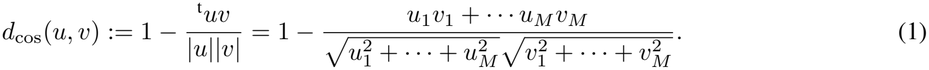

Here, *u* and *v* describe a pair of spontaneous neural activities, *u* = (*u*_1_, *· · ·, u*_*M*_ ), *v* = (*v*_1_, *· · ·, v*_*M*_ ) ∈ ℝ^*M*^ (*M* ∈ ℕ).

Grounded on the above assumption, what we seek is a matching method that preserves the distance structures, or the dissimilarity structures, between a pair of individuals. To achieve this goal, we found that a mathematical framework called Gromov-Wasserstein optimal transport (GWOT) is suitable, which is described in detail in the following section.

### 2.2 GWOT for Neuronal Matching using Spontaneous Neural Activity

In this study, we utilize a mathematical framework called the Gromov-Wasserstein optimal transport, or GWOT for short [39, 38], to find neuronal matching. GWOT, in short, aims to find the optimal way of matching that preserves the dissimilarity or distance structure. Differently put, we seek the optimal transport plan from one distribution to another distribution when we have only access to the distances between the points within the domain and the target distributions (Fig. 2).

**Figure 2:**
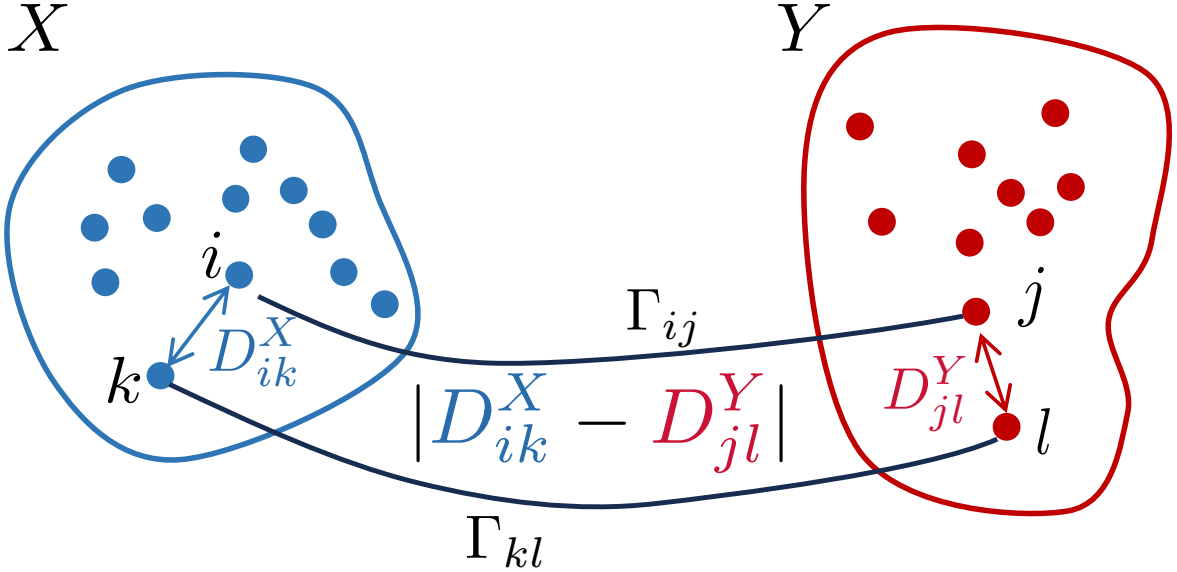
Gromov Wasserstein Optimal Transport (GWOT). Given distributions with supports in different metric spaces *X* and *Y* . This illustration is based on [38].

Let us formulate GWOT in a more formal manner, following [38] (Fig. 2). We summarized the notation that we used in Appendix A.

#### Problem 1

(GWOT). Let *X, Y* be metric spaces equipped with distances *d*_*X*_, resp., *d*_*Y*_ . We assume a discrete probability measure on each metric space is given as 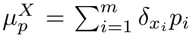 and 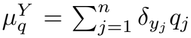, where 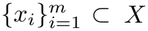, 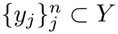, *p* ∈ Σ_*m*_ and *q* ∈ Σ_*n*_. GWOT problem is formulated as the next optimization problem:

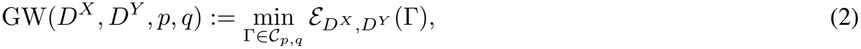

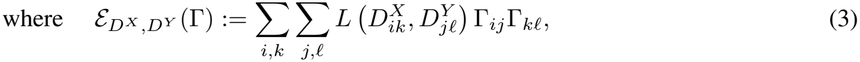

where 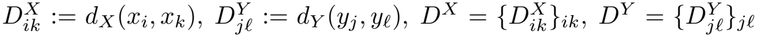, and *L* : ℝ_*≥*0_ *×* ℝ_*≥*0_ *→* ℝ_*≥*0_ is a measure of discrepancy between a pair of distances.

We set *L* as the quadratic loss 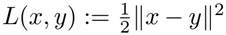 as this is the most common choice [38]. We also note that we can rewrite the cost function (Eq. (3)) as below,

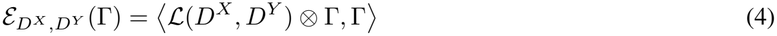

where 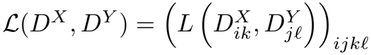.

The idea behind this minimization is to learn a transport plan Γ that best aligns the internal geometry of the two point clouds. Unlike classical optimal transport, which assumes a known cost *c*_*ij*_ between each pair (*x*_*i*_, *y*_*j*_), GWOT relies only on the within-space distance matrices *D*^*X*^ and *D*^*Y*^. The objective in Eq.(3) selects Γ so that pairs that are close in *X* remain close after being matched in *Y* (and vice versa), thus preserving overall distance structure. Further supplementary information on GWOT is provided in Appendix B.

Throughout this work we focus on the uniform case *p*_*i*_ = 1*/m, q*_*j*_ = 1*/n* (*∀i, j*), depicted by equally sized dots in Fig. 2. GWOT can be readily solved using the algorithm described in Appendix C.

### 2.3 GWOT with Multiple Distance Matrices (GWOT-MD)

In this section, we are to address a possible limitation of GWOT for neuronal matching, i.e., the inability to consider time-delayed structures, and introduce a new matching called GWOT-MD.

#### Incorporating time delay structures

Although applying the standard GWOT framework is a promising starting point for neuronal matching using spontaneous activity, careful consideration should be given to the choice of the distance matrix used to characterize the dissimilarity of neurons’ firing patterns. Relying solely on an equal-time correlation (as formulated in Problem 1) overlooks a crucial aspect of neural dynamics, i.e., time-delayed relationships. Because time-delayed functional connectivity characterizes spontaneous neural activities [33, 40, 41], incorporating this temporal structure may improve the extraction of precise functional correspondence between neurons. Therefore, we expanded our approach to match distances defined not only simultaneously but also across a range of time delays.

To quantify the time delay structure of spontaneous neural activities, we defined the distance between time series delayed by *τ* in a similar manner to autocorrelation or autocovariance of a time series. That is, given *u* = (*u*_1_, *· · ·, u*_*M*_ ), *v* = (*v*_1_, *· · ·, v*_*M*_ ) ∈ ℝ^*M*^ (*M* ∈ ℕ), the time-delayed cosine distance is defined as

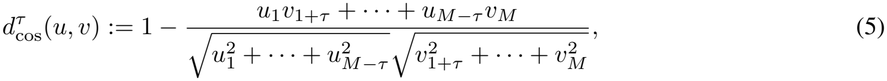

where the time delay *τ* ∈ {0} ∪ ⟦*M −* 1⟧. For a negative delay *τ <* 0, we define 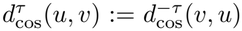, which is equivalent to extending Eq. (5) by taking the sums over the overlapping index range; the distances 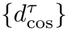 are thus defined for all integer *τ* with |*τ* | ≤ *M −* 1. Note that, because 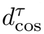 is generally asymmetric, the delays +*τ* and *−τ* carry complementary (mutually transposed) information, i.e., 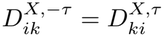. To match distances defined between time delays as closely as possible, we need to extend GWOT so that the matching matrix also matches the structure defined between time delays. We describe in detail how we addressed this problem in the following section.

#### GWOT-MD

To consider a matching procedure that takes into account the time-delayed structures, we extend GWOT to GWOT-MD to incorporate time delay structures, formulated as follows.

##### Problem 2

(GWOT-MD). Let *X, Y* be metric spaces equipped with finite sets of distances 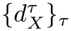, resp., 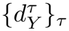. We set *p, q*, 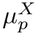, 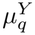 likewise in Problem 1. GWOT-MD problem is formulated as the next optimization problem:

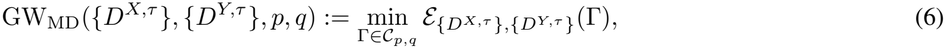

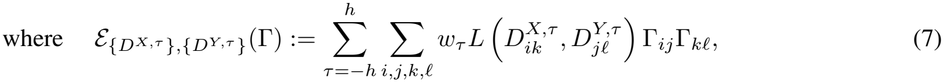

where *h* ∈ ℕ ∪ {0}, 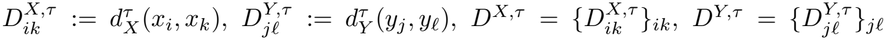, and *L* : ℝ_*≥*0_ *×* ℝ_*≥*0_ *→* ℝ_*≥*0_ is a measure of discrepancy between a pair of distances.

As seen by the cost function Eq. (7), the GWOT-MD problem tries to find a matching that makes each 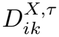 and 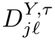 as close as possible. This forms an extension of GWOT, where matching is only done for distances 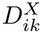 and 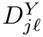. GWOT-MD contains the original GWOT under *h* = 0 and 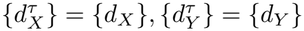.

GWOT-MD can be readily solved with a similar algorithm that we employ in GWOT. We sketch this algorithm; see Appendix C for more details. We rewrite the cost function defined in Eq. (7) as

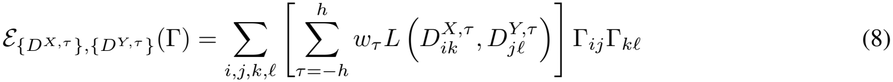

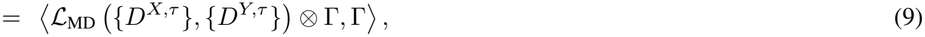

where

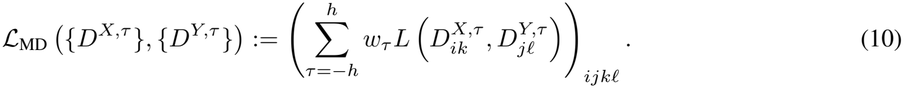

Considering that the form of the cost function (Eq. (9)) is analogous to the one in Eq. (4), we notice that we only have to replace *ℒ*(*D*^*X*^, *D*^*Y*^ ) to *ℒ*_MD_ ({*D*^*X,τ*^ }, {*D*^*Y,τ*^ }) in the computation. This consequently indicates that we can inherit the solution algorithm of GWOT to solve GWOT-MD.

As the metrics 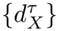 and 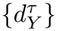, we let 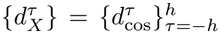 and 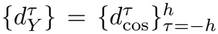 with *h* ∈ ℕ. Technically, 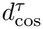 is not a metric in the mathematical sense in that the symmetry, 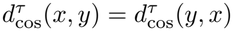, does not generally hold. We, however, relaxed the condition of 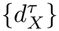 and 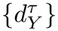 being distances in a strict sense, and substituted the values of 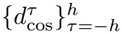 as computed from the time series data. In this study, we treated all delays equally and set *w*_*τ*_ = 1 *∀τ* .

## 3 Results

To test the efficacy of our approach, we applied our method to calcium imaging data of *C. elegans* neurons under spontaneous activity. We chose *C. elegans* for the test animal due to the stereotypy in the neural system, composed of 302 neurons with their own names (which we call neuron IDs) in any individual [42]. The neurons of the same ID are known to have relatively fixed functions in different individuals [43, 26], although with some exceptions [23, 24]. As we seek functional matching, we used neuron IDs as reference, or tentative ground truth, for estimated matching.

To assess our approach across spontaneous activities with different properties, we used three openly available datasets recording spontaneous calcium imaging of *C. elegans* under freely moving [36] and immobilized [26, 37] states; their details are given in Section 5.1 and Table 3.

### 3.1 Overview of neuronal matching and its evaluation

For each pair of individuals, we applied GWOT and GWOT-MD to calcium imaging time series of all recorded neurons. From the calcium imaging time series data (Δ*F/F*_0_), we computed simultaneous and time-delayed cosine distance matrices for every pair of neurons within each individual (Eqs. (1), (5)), and used these distance matrices as inputs to the GWOT objective (Problem 1) and the GWOT-MD objective (Problem 2) (Note that GWOT is considered as a special case of GWOT-MD, where the maximal time delay step *h* is set to 0). Solving GWOT or GWOT-MD yields an optimal transport plan Γ^*^, which we refer to as the *matching matrix*: the entry 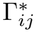 represents how strongly neuron *i* of the first individual is matched to neuron *j* of the second individual. Note that the computation of Γ^*^ does not use neuron identity labels.

To assess the agreement between the matching and known neuron identities, we used pre-identified labels only for evaluation. Given Γ^*^, we defined the *top-k* ratio as the fraction of pre-identified neurons whose counterpart in the other individual appears among their *k* largest entries in Γ^*^ (with *k* = 1, 5, 10; Fig. E.1). Unless otherwise noted, we treated left/right homologous neurons (e.g., ABVL and ABVR) as the same neuron when computing these ratios. We computed top-*k* ratios for all pairs of individuals in each dataset and used them as our main quantitative measure of matching quality.

### 3.2 Matching between Paired Individuals

Across pairs of different individuals, the unsupervised GWOT-based matching achieved higher median top-*k* ratios compared to the baseline upcrossing-count method, demonstrating its basic efficacy in functional neuronal alignment (Fig. 3 (a) & (b), “Different”). As a naïve unsupervised baseline, we ranked neurons in each worm by their upcrossing (spike) counts and aligned them in this order (see Appendix L for details). The box plots in Fig. 3 (a) marked as *Different, GWOT* show that in freely moving individuals, the median top-1, top-5, and top-10 ratios across directed pairs were 7%, 24%, and 35%, respectively; in the immobilized individuals (Fig. 3 (b)), the corresponding medians were 10%, 33%, and 46%. These medians exceeded the corresponding naïve medians (2%, 8%, and 15% in freely moving individuals; 0%, 7%, and 14% in immobilized individuals). These results show that GWOT can provide a reasonable solution to the neuron matching problem using spontaneous neural activity.

**Figure 3:**
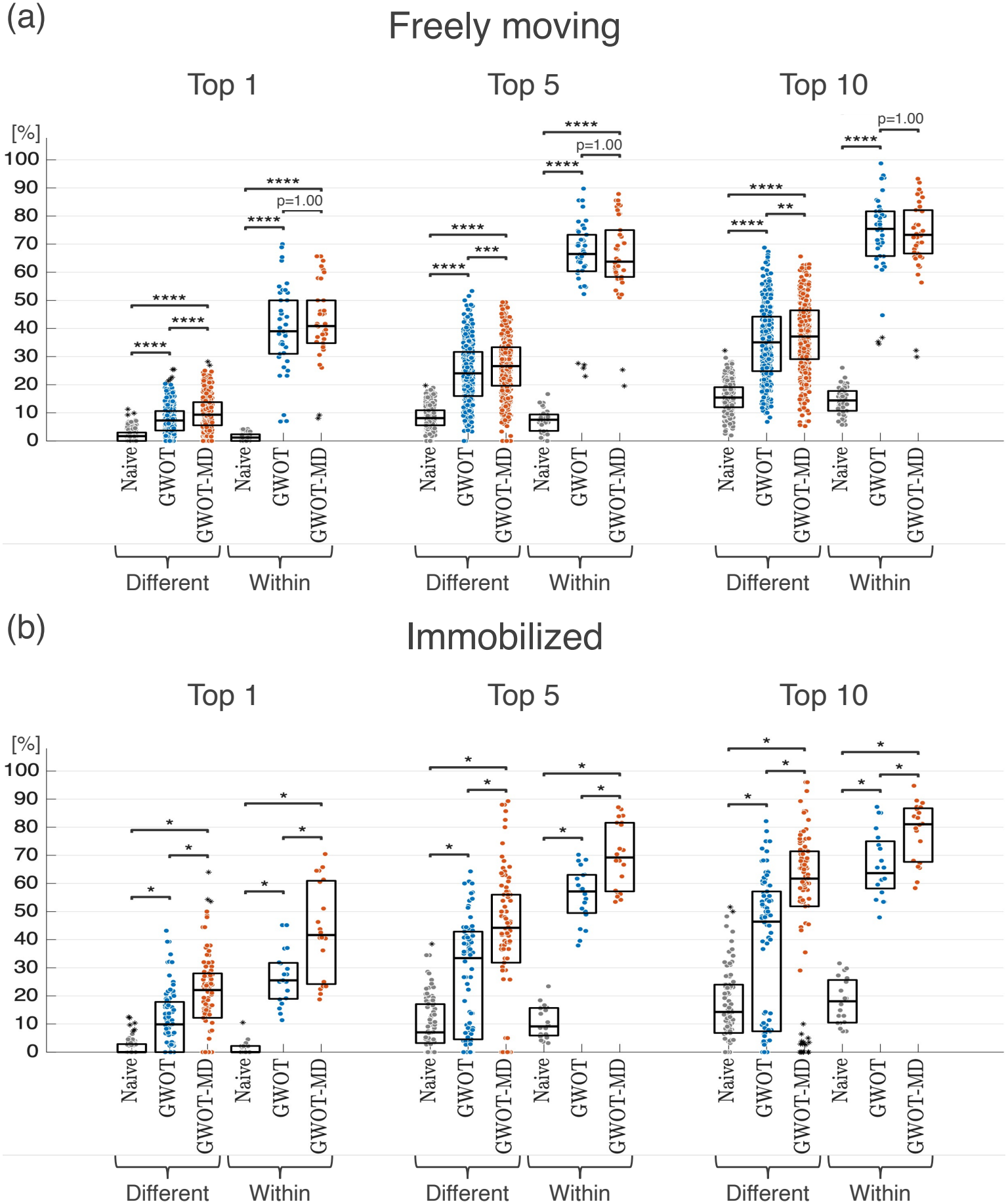
**a. Top-1, 5, and 10 matching ratios between freely moving individuals.** Top-*k* matching ratios of 21 freely moving individuals are plotted. Each point under “Different” represents one directed matching task from a source worm to a target worm (420 tasks); the two directions for a worm pair are shown separately. Each point under “Within” represents one direction of matching between the first and second halves of the same individual’s recording. Naïve: results using naïve control method (detail in Appendix L), GWOT: results for GWOT, GWOT-MD: results for GWOT-MD. The time delay *h* is set to 10, which roughly amounts to 6 seconds in actual time. **b. Top-1, 5, and 10 matching ratios between immobilized individuals**. Top-*k* matching ratios of 10 immobilized individuals are plotted. Each point under “Different” represents one directed matching task from a source worm to a target worm (90 tasks); the two directions for a worm pair are shown separately. Each point under “Within” represents one direction of matching between the first and second halves of the same individual’s recording. Naïve: results using naïve control method (detail in Appendix L), GWOT: results for GWOT, GWOT-MD: results for GWOT-MD. The time delay *h* is set to 20, which roughly amounts to 6 seconds in actual time. Boxes span the 25th to 75th percentiles, and central lines indicate medians. These boxes describe the distribution of task-level accuracies and are not confidence intervals. For method comparisons, cross-individual accuracies were first averaged over target worms for each source worm; within-individual accuracies were averaged over the two directions for each worm. Left–right homologues were treated as equivalent. Methods were compared using two-sided Wilcoxon signed-rank tests, with Holm correction across the nine method-by-top-*k* comparisons separately for each dataset and for “Different” and “Within”. One to four stars indicate adjusted *p <* 0.05, 0.01, 0.001, and 0.0001, respectively; exact *p* values are provided in Table I.1.

The incorporation of temporal dynamics through GWOT-MD further improved matching performance over the standard zero-lag GWOT in both locomotive states. We present in Fig. 3 (a) the top-*k* ratios yielded in GWOT-MD under *h* = 10 in the freely moving individuals and in Fig. 3 (b) those under *h* = 20 in the immobilized individuals, both of which amount to about 6 seconds in actual time, labeled as *GWOT-MD*. We report the results under *h* = 10 (freely moving) and *h* = 20 (immobilized) as we found that the top-*k* ratios under a range of *h* values (Appendix F) plateaued around those values. In the freely moving individuals, the median top-1, top-5, and top-10 ratios across directed pairs increased under GWOT-MD compared to GWOT from 7% to 9%, 24% to 27%, and 35% to 37% (Fig. 3 (a)). In the immobilized individuals, the corresponding medians increased from 10% to 22%, 33% to 44%, and 46% to 62% (Fig. 3 (b)). These results demonstrate that incorporating time delays improved the matching to the pre-identified labels.

Within-individual matching provides an empirical upper bound for cross-individual matching. Because spontaneous neural activity is non-stationary, even alignment within the same brain cannot be perfect. We therefore applied the identical matching procedure between the first and second halves of the time-series data from each individual. These within-individual ratios were roughly 2 to 4 times higher than those between different individuals (Fig. 3 (a) & (b), “Within”). Cross-individual matching recovered 25% to 50% of this bound, indicating that functional relational structure is conserved across worms.

### 3.3 Comparison of identification accuracy with image-based methods

Despite relying solely on neural activity without physical location data, our “majority vote” identification accuracy was comparable to established automated methods that utilize image-based information (Table 1), more specifically, neuronal positioning. While the results in Section 3.2 demonstrate that our unsupervised method performs well above chance, the comparison of this performance with state-of-the-art neuronal identification methods remains unclear. Therefore, we employed a “majority vote” strategy to evaluate our matching results in the context of standard neuronal identification benchmarks. To further examine the matching results using GWOT-MD, we need to compare our results to previous works. We found that no previous study reported *matching* accuracy between two specific *C. elegans* individuals, as far as we searched. Rather, most studies, including [11], report how well they *identified* the labels of the neurons, or neuron IDs, in an individual. Therefore, to fairly compare our matching results to the previous study, we performed what we call the “majority vote” to utilize our matching results for neuron identification. In this majority vote, we estimated the label of a neuron in an individual by “voting” based on matching results with nine teacher worms whose labels were known in advance. We tentatively allowed five votes for each teacher worm. See Appendix H for details.

**Table 1:**
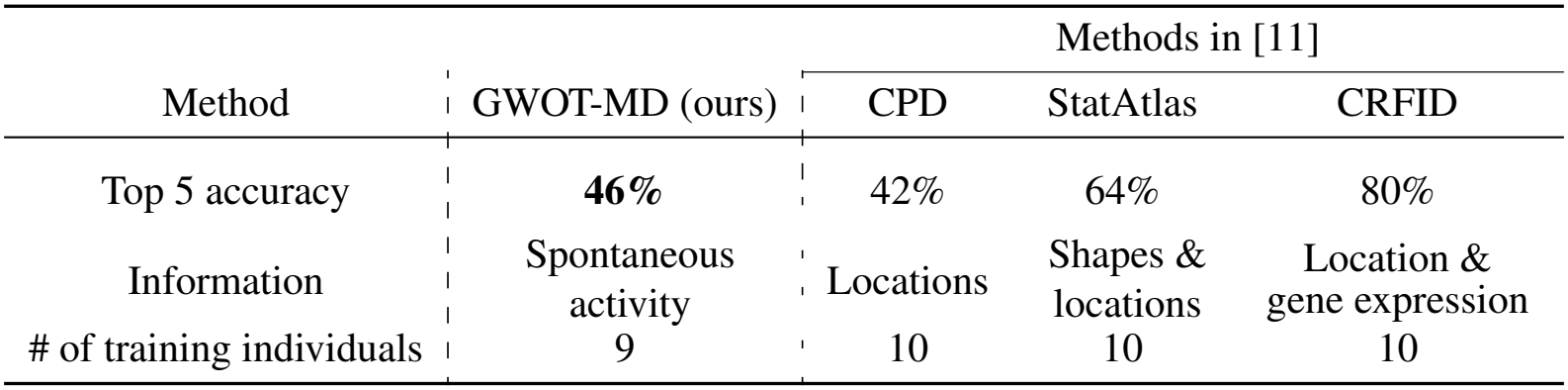
Top-5 identification accuracy: activity-based majority voting and image-based methods. Median values of the top 5 accuracies are shown. The results of CPD [44], StatAtlas [13], and CRFID [14] were based on [11].

Our majority vote results showed a competitive identification performance compared to one of the methods in [11] using locational information of neurons (Table 1). In [11], three methods —CPD [44], StatAtlas [13], and CRFID [14] —were employed for automated neuronal identification, and they utilize different information as shown in Table 1. In this table, we pooled our identification results across the freely moving and the immobilized individuals, as the results in [11] were a mixture of several datasets of different locomotive states. Because the freely moving dataset contributes far more individual pairs than the immobilized dataset, this pooled median (46%) is dominated by, and hence nearly coincides with, the freely moving value; the immobilized individuals alone reach a higher accuracy of 57% (Appendix H). We found that our result of 46% top 5 accuracy was better than CPD (42%), but worse than StatAtlas (64%) and CRFID (80%) (Table 1). Note that our results and those in [11] cannot be compared in a strictly fair manner, since our model uses as training various combinations of 9 individuals in each dataset while each model in [11] uses as training 10 pre-determined individuals. The accuracy of the proposed turned out as good as or slightly better than that obtained using locational information, but worse than those using locational, morphological, and genetic information.

### 3.4 Matching of Functionally Similar Neurons

The preceding analyses evaluated matching primarily against pre-identified neuron labels, treating left–right homologues as equivalent. Neuronal identity provides a useful but imperfect proxy for shared function, so we additionally asked whether the estimated matches preserved a coarser functional grouping. We constructed an operational grouping from the cell-list annotations of [45], using the combination of annotated cell type, cell category, and sensillum or modality.

Because any coarser grouping can increase matching accuracy, we therefore asked whether the groups based on the annotations of [45] gave higher accuracy than random groups of the same sizes. For each dataset, we permuted group IDs 10,000 times among official neuron labels identified in at least one evaluated individual, thereby preserving the number of observed labels in each group. The matching matrices and their top-*k* predictions were held fixed. For each assignment, we recalculated the mean accuracy across directed individual pairs. Figure 4 shows the pair-level accuracies for the groups based on the annotations of [45] (orange points and boxes) and the dataset means under random group assignments (gray points and boxes). The permutation test assessed how often random assignments produced an accuracy at least as high as the observed value; aggregation and multiple-comparison adjustment are described in Methods, Section 5.4. The corresponding GWOT results are shown in Appendix Fig. J.1.

**Figure 4:**
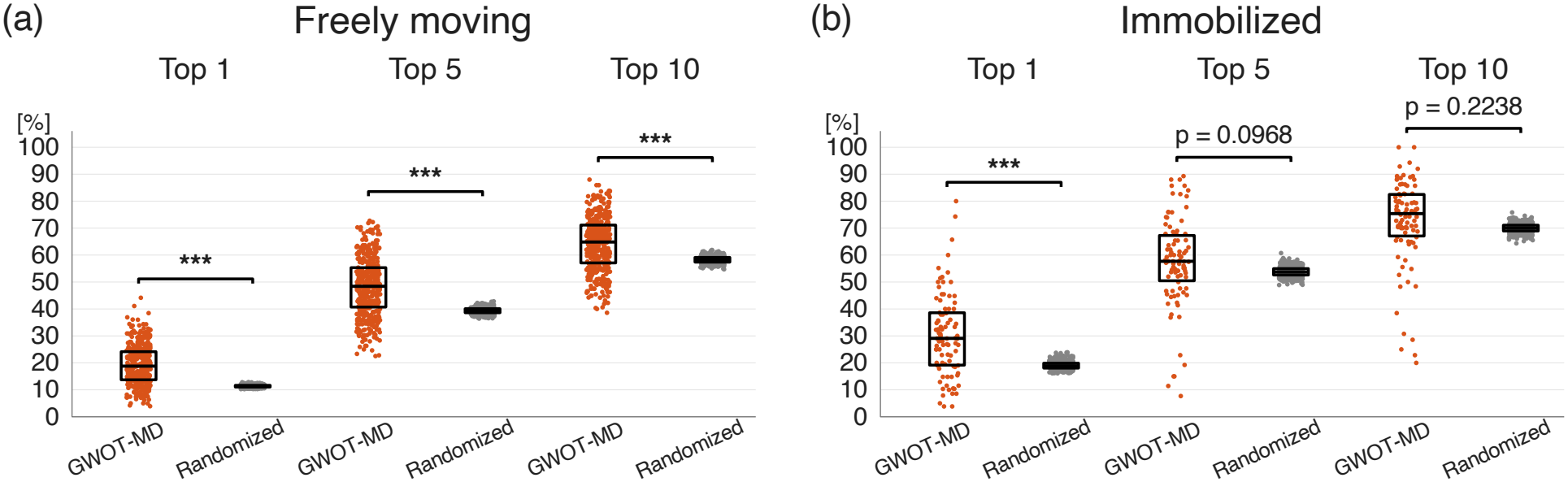
Comparison of matching under a functional-group criterion and size-matched random groupings. **a.** Top-1, top-5, and top-10 matching ratios for GWOT-MD in freely moving recordings. **b**. Corresponding ratios in immobilized recordings. A prediction was correct if any top-*k* candidate shared the labeled target neuron’s group, defined from the cell-list annotations of [45]. Orange points show ratios for all directed individual pairs (420 pairs from 21 freely moving individuals; 90 pairs from 10 immobilized individuals). Gray points show dataset-mean ratios under size-preserving random group assignments with predictions held fixed. For display, 500 of the 10,000 assignments were sampled without replacement. Boxes use all values: pair-level ratios for GWOT-MD and all 10,000 assignment means for the randomized condition. Boxes span the 25th–75th percentiles, and central black lines mark medians. Brackets indicate one-sided permutation tests comparing the observed dataset mean with the randomized dataset means, with Holm adjustment across both methods and three top-*k* levels within each dataset. One to four stars indicate adjusted *p <* 0.05, 0.01, 0.001, and 0.0001, respectively; numerical labels report adjusted *p* values when *p ≥* 0.05. Observed dataset means and exact *p* values are reported in Table J.1.

In the freely moving dataset, the observed statistic exceeded the randomized means for GWOT-MD at top-1, top-5, and top-10 (Fig. 4(a)). The minus-randomized-median differences ranged from 5.9 to 8.9 percentage points. Thus, the observed functional-group matching accuracy was higher than the median accuracy under random group assignments across all three top-*k* conditions in the freely moving recordings.

In the immobilized dataset, the difference between the mean accuracy for the groups based on the annotations of [45] and the randomized means was largest at top-1 (Fig. 4(b)). For GWOT-MD, the observed top-1 accuracy was 30%, compared with a median of 19% under random assignments, a difference of 11.4 percentage points. At top-5 and top-10, the corresponding differences were 3.7 and 2.3 percentage points, although the observed means were less clearly separated from the variation under random assignments.

Overall, the permutation tests for GWOT-MD supported higher accuracy for the groups based on the annotations of [45] than for size-matched random groupings at all three top-*k* levels in the freely moving dataset and at top-1 in the immobilized dataset. The observed means also exceeded the randomized medians at top-5 and top-10 in the immobilized dataset. Together, these results suggest that GWOT-MD can match neurons in a way that reflects their functional grouping.

### 3.5 Easy- and Hard-to-match Neurons

To gain deeper neuroscientific insight from our matching results, we examined which neurons tended to receive low or high normalized ranks across the directed individual pairs in which their labels were present. We hypothesized that “easy-to-match” neurons —those with highly preserved dissimilarity structures across individuals —play fundamental, conserved roles in baseline spontaneous activity. Conversely, “hard-to-match” neurons might exhibit higher inter-individual variability, reflecting context-dependent or idiosyncratic activity patterns that do not rigidly preserve functional dependencies.

Consistent with this hypothesis, the neurons classified as easy to match in both datasets included command interneurons known to be central to spontaneous behavior. As shown in Table 2, AIB, AVA, AVE, and RIM had median normalized ranks below 10% in both the freely moving and immobilized datasets. These specific neurons are well-documented as the core hubs orchestrating global brain dynamics and spontaneous motor commands in *C. elegans* [26]. URYDL was the only neuron classified as hard to match in both datasets. Detailed extraction methods are provided in Appendix K, and further biological implications of these neuronal groups are explored in the Discussion.

**Table 2:** Easy- and hard-to-match neurons. Only neuron labels meeting the appearance criterion in both datasets (at least 6 of 21 freely moving recordings and at least 3 of 10 immobilized recordings) are included. “Only” refers to classification as easy or hard in only one dataset. *†*: both left (L) and right (R) neurons satisfied the criterion.

|  | Easy to match | Hard to match |
|---|---|---|
| Both | AIB †, AVA †, AVE †, RID, RIML, RIV † | URYDL |
| Only in freely moving | RIBL, RMED, URYVL | RIS, RMEL, RMEV, SMDD † |
| Only in immobilized | OLQDR, RMEV, SMDDR, SMDV †, VB2 | – |

## 4 Discussion

In this study, we proposed a novel method for neuronal matching using spontaneous neural activity by only relying on the similarity structures of neurons’ firing patterns. As spontaneous activity data is more accessible and abundant than data with stimuli, our matching method using spontaneous activity can be a complementary method to match functionally equivalent neurons. Also, matching estimated by spontaneous activity can generalize better than that estimated by stimulus-based method, since the neural activity ranges broader representational spaces [31]. The proposed method is based on an optimization problem that we named GWOT-MD. We extended the normal GWOT to establish GWOT-MD to incorporate the dissimilarity structures among neurons of different time points. As a test of the efficacy of our approach, we applied the proposed framework to *C. elegans* calcium imaging data under the freely moving and immobilized states. We then computed the ratio of how much our matching result coincided with the neuron labels given in the dataset. The resulting matching ratios were higher than the naïve control (Fig. 3). We also compared our results to previous image-based methods for neuron label identification, achieving a top-5 accuracy comparable to models utilizing neuronal locations (Table 1).

To the best of our knowledge, this is the first study that tackled functional neuronal matching by only using spontaneous neural activity. The proposed framework has the potential to be useful in a wide range of applications, such as in cases where one cannot obtain morphological or locational information, or in conjunction with such information.

### 4.1 The Role of Temporal Dynamics in Functional Identity

The superior matching performance of GWOT-MD over standard GWOT suggests that a neuron’s functional identity is better captured by its time-lagged relational dynamics than by its instantaneous correlations (Fig. 3). Consequently, matching the temporal relational profiles of neurons —how each neuron relates to others across a range of time lags —captures aspects of functional similarity that are not visible from instantaneous correlations alone. Furthermore, Appendix Fig. F shows that the matching ratio plateaus at about *h* = 10 and *h* = 20 in freely moving and immobilized individuals, respectively, both of which amounts to about 6 seconds in actual time. This plateau suggests that most of the useful information for matching is contained in a finite time step length window of spontaneous activity, which amounts to about 6 seconds. Including delays up to the 6-second window allows GWOT-MD to exploit richer temporal relational profiles, whereas adding longer delays appears to contribute little additional signal and may mainly introduce redundant or noisy features. From a practical point of view, matching performance was relatively robust to the precise choice of *h* after reaching the observed plateau, so moderate values of *h* can be used without extensive hyperparameter tuning.

### 4.2 Conserved Functional Architecture Across Individuals

The ability of our activity-based framework to achieve identification accuracies comparable to established location-based models [11] implies that the relational architecture of spontaneous neural activity is conserved across individuals (Table 1). We speculate that this fairly large value of identification accuracy is attributed to the same neurons having similar relationships if averaged over many individuals. Our approach, using the neuronal activity time series solely, can work as a complementary method to identify neurons, which can be employed with the image-based methods in tandem.

The low median normalized ranks of specific command interneurons in both datasets suggest that the relational activity patterns of these core hub circuits are comparatively stereotyped across individuals, whereas other neurons show greater variability (Table 2). We found that many neurons known to serve as core hubs for spontaneous motor commands (e.g., AIB, AVA, AVE) emerge as the easy-to-match neurons, as discussed in section K. Additionally, by Table 2, we found that RIB matched well only in the freely moving individuals. The fact that RIB matched well exclusively in freely moving individuals likely reflects its role in controlling locomotion velocity in *C. elegans* [46]. An interesting finding is that neurons RMEV and SMDDR showed a discrepancy of matching in the two datasets, that is, they were hard-to-match in the freely moving individuals, but easy-to-match in the immobilized individuals. While this discrepancy may stem from inter-individual variability, it could also reflect state-dependent behavioral shifts. SMDDR is said to be related to local search behavior [47], which is a series of motions that *C. elegans* exhibits under the removal of food. This can be interpreted as consistent, as the immobilized individuals were deprived of food in the environment and consequently showed local search behavior [26]. We could not find a plausible explanation for why RMEV showed this discrepancy. Elucidating the precise biological or state-dependent drivers that make certain neurons more amenable to matching remains an important direction for future research.

### 4.3 Limitations and Future Directions

Pre-identified neuron labels provide a practical reference for evaluating correspondence, but they are an indirect proxy for shared function because neurons with the same identity can vary across time, context, or individuals [22, 23, 24, 25]. The Cook-derived operational grouping provides a complementary, coarser evaluation, but it is also annotation based rather than a direct measurement of functional equivalence. For GWOT-MD, the permutation tests supported higher accuracy for the groups based on the annotations of [45] than for size-matched random groupings across the three tested top-*k* levels in the freely moving dataset and at top-1 in the immobilized dataset; the higher-*k* immobilized results were less clearly separated from the variation under random group assignments. These comparisons are conditional on the saved matching predictions and the tested grouping. They do not directly measure the function of individual matched neuron pairs, and the random-assignment distributions do not quantify uncertainty in accuracy for a new population of worms. The present results therefore support the feasibility of activity-based functional correspondence under the tested annotation scheme without establishing that every estimated match is functionally equivalent. Developing evaluation metrics that probe function more directly remains an important direction for future work.

Apart from GWOT-MD, some extensions of GWOT have potential applications in neural or biological data, such as partial GWOT [48], or unbalanced GWOT [49, 50]. Roughly speaking, these extensions relax the mass conservation constraints, allowing only a subset of the distributions to be matched. The difference between the two is that while in the former the amount of distributions to be matched is fixed, in the latter the amount is not fixed and is optimized. They are thought to be robust if there are outlier points in the distributions, which, even in a small number, are known to spoil matching results [48, 30]. A pioneering example of the use of unbalanced GWOT in biology can be found in [51, 52], where the authors aligned single-cell multi-omics data with promising results. Partial and unbalanced GWOT could work better in matching than the conventional GWOT-based method that we applied in this work —particularly in *C. elegans* matching problems, where some of the neurons in both individuals are not supposed to match. A practical challenge in deploying these extensions, however, lies in the difficulty of hyperparameter tuning. We leave future studies to the pursuit of using these extensions for a solution for neuronal matching.

Our GWOT-based approach can be applicable not only to the neuronal level matching but also to matching of coarser modalities, such as voxels in functional magnetic resonance imaging (fMRI) data [30]. This is because our framework just needs two sets of distance matrices, each of which measures functional distance computed between two regions. Once such distance matrices are constructed, GWOT or GWOT-MD can be used to align the relational structure of activity across subjects in essentially the same way as for single neurons. Exploring these extensions to systems-level modalities will be an important and promising direction for future work.

## 5 Methods

### 5.1 Description of *C. elegans* data

We evaluated our framework using openly available calcium imaging datasets of *C. elegans* spontaneous neural activity. *C. elegans* serves as an ideal test subject due to its highly stereotyped nervous system, wherein the 302 constituent neurons have well-documented identities and relatively conserved functions across individuals. We utilized these pre-identified neuron IDs as the reference (tentative ground truth) to assess our functional matching.

We used data from three different openly available datasets that record spontaneous neural calcium imaging data of *C. elegans*. The details of these datasets are available in Table 3. One of these datasets consists of spontaneous recordings of freely moving individuals [36]; the other two datasets consist of spontaneous recordings of immobilized individuals [26, 37]. We excluded one immobilized individual in [37] from the analysis because its unusually high frame rate was considered as an outlier and thus problematic in later analysis. We merged the latter two datasets into a single extended dataset to increase the number of pairs of immobilized individuals, because the number of immobilized individuals in each dataset was rather small (*n* = 5 and 5) compared to the freely moving individuals (*n* = 21). For each individual in each dataset, 30-95% of the recorded neurons are pre-identified via visual inspection by experts. We note that, as can be seen from Table 3, the numbers of the pre-identified neurons differ among individuals, and therefore the numbers of neurons with common labels differ among individual pairs. Fig. D.1 shows the numbers of neurons with common labels for each dataset.

**Table 3:** The overview of *C. elegans* datasets. In this study, we chose three datasets that include spontaneous neuronal activity under two different states: freely moving and immobilized. An individual in [37] was excluded from analysis because of its exceedingly large FPS (5.05 Hz). FPS = frames per second.

| Dataset | State | *n* | Duration | FPS | # neurons | # pre-identified neurons |
|---|---|---|---|---|---|---|
| [36] | Freely moving | 21 | ≈ 16 min. | 1.67 Hz | 109-153 | 60-111 |
| [26] | Immobilized | 5 | ≈ 15 min. | 2.80 - 3.07 Hz | 109-135 | 31- 47 |
| [37] | Immobilized | 5 | ≈ 15 min. | 3.06 - 3.82 Hz | 125-154 | 47- 58 |

### 5.2 Procedure and Evaluation of Matching

In this section, we illustrate how we applied our framework using GWOT-MD to the *C. elegans* calcium imaging data and how we evaluate the matching result. The procedure of GWOT-MD is summarized in Fig. 5.

**Figure 5:**
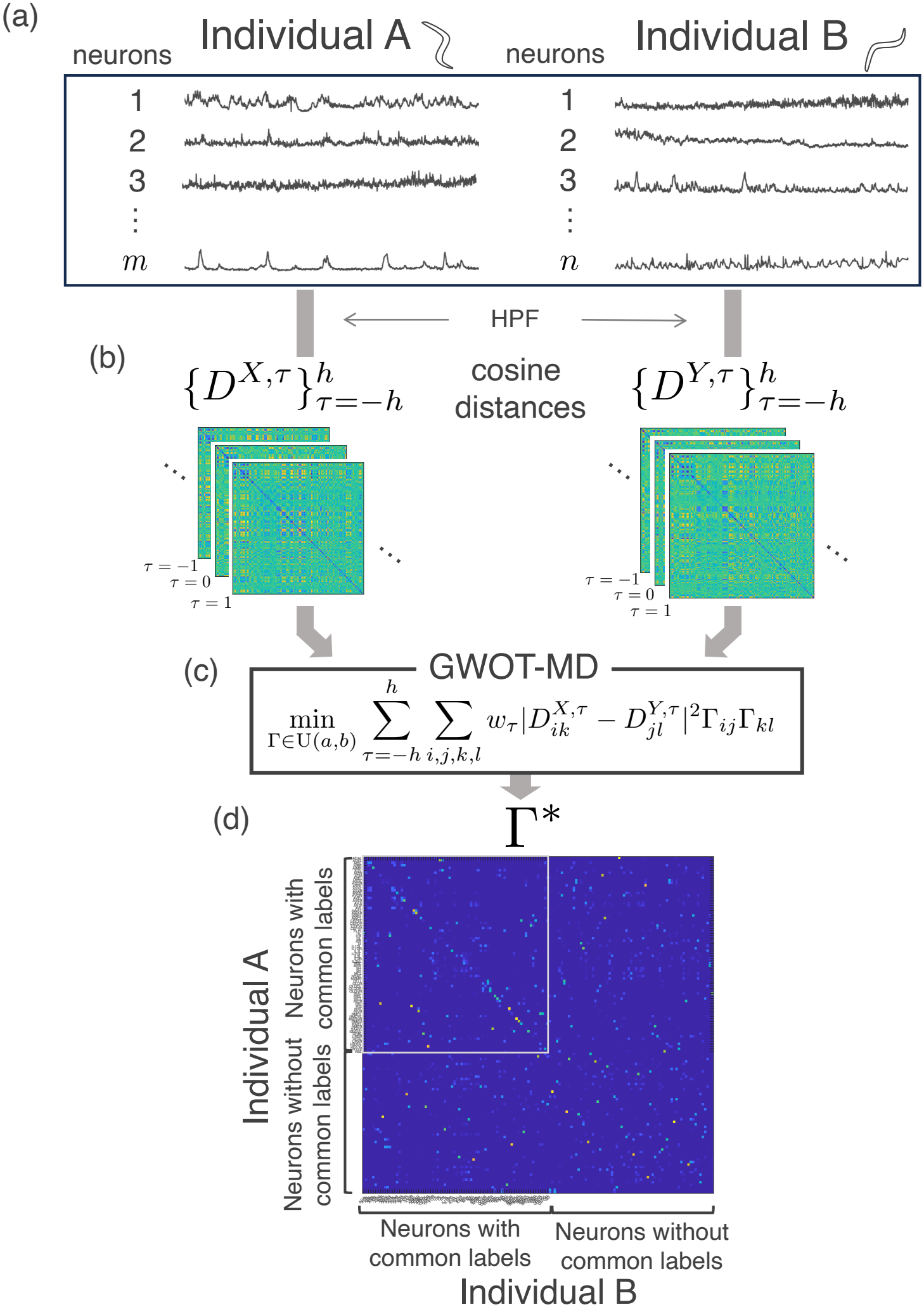
Procedure of neuronal matching of *C*.*elegans*. (a) We show an example using two individuals, A and B. The data are actual data of two individuals in [36]. (b) After applying a high pass filter, distance matrices (Eq. (5)) are computed. (c,d) We solved GWOT-MD using these distance matrices to obtain the optimizer Γ^*^, or the matching matrix. For ease of understandability, we rearranged the rows and columns in Γ^*^ so that the neurons with common labels in Individual A and B come to the left top (framed in white square) in the same lexicographical order. HPF = high pass filter.

As a preprocessing step, we first applied the first-order Butterworth high-pass filter with 0.01Hz cutoff on every calcium imaging time series Δ*F/F*_0_ to eliminate global trends.

We next computed the cosine distance matrices between individual pairs and found for the optimal transport plan Γ^*^ in GWOT-MD framework (Fig. 5). For each pair of individuals (Fig. 5(a)), we first compute the simultaneous and time-delayed cosine distances (Eqs. (1), (5)) across all recorded neurons to capture their intra-individual relational structures (Fig. 5(b)). Notably, while the recording frame rates (FPS) varied slightly among the immobilized datasets (2.80–3.82 Hz), we computed the time-delayed distances using raw frame steps (*τ* ) without explicit temporal interpolation, assuming the timescales were sufficiently comparable. The distances obtained were then fed into GWOT-MD objective (Fig. 5(c)) to find the optimal transport plan Γ^*^. This resulting matching matrix Γ^*^, which we call the *matching matrix* hereafter, assigns correspondence weights between the neurons of the two individuals; specifically, the entry 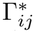 represents the weight of neuron *i* in the first individual mapped to neuron *j* in the second. Fig. 5(d) exemplifies the matching matrix Γ* between two freely moving individuals.

To evaluate the accuracy of this matching, we quantified how well the resulting Γ^*^ aligned with the pre-identified ground-truth labels using the top-*k* ratio (*k* = 1, 5, 10) introduced in Section 3.1 (see Fig. E.1 for details). Since our principal purpose is to match neurons of similar functions, we identified right and left neurons of the same kind unless otherwise noted (e.g., the neurons ABVL and ABVR are identified and considered as the same neuron). We computed the top-*k* ratio of Γ^*^ of all pairs in each dataset.

A qualitative example of this alignment is shown in Fig. 5(d). By reordering the rows and columns so that neurons with shared labels appear in identical lexicographical order at the top left, successful matching manifests as high values along the diagonal (resembling an identity matrix) with sparse off-diagonal entries, visually confirming the agreement between the unsupervised transport plan and the predetermined identities.

### 5.3 Method comparisons for pairwise matching

For the method comparisons in Fig. 3, we averaged cross-individual accuracies over target worms within each source worm, and within-individual accuracies over the two directions within each worm. We applied two-sided Wilcoxon signed-rank tests to the paired individual-level values, with Holm correction across the three method comparisons and three top-*k* levels separately for each dataset and matching setting. Details and the unadjusted and adjusted *p* values are provided in Appendix I.

### 5.4 Functional-group label-permutation test

We assessed functional-group correspondence using operational groups defined by unique combinations of cell type, cell category, and sensillum or modality in the annotations of [45]. For each source label identified in both worms, a match was correct if any of its top-*k* labeled target predictions belonged to the same group as the corresponding target label. Using the saved GWOT and GWOT-MD couplings, we converted each directed task to an accuracy, averaged these accuracies over targets within each source worm, and then averaged equally across source worms.

For each dataset, we generated 10,000 random group assignments by permuting group IDs among neuron labels observed in at least one evaluated worm, preserving group sizes. We compared the observed mean accuracy with those obtained under these assignments using a one-sided permutation test and applied Holm correction across the six combinations of method (GWOT and GWOT-MD) and top-*k* (*k* = 1, 5, 10), separately within each dataset. Details of the randomization, statistical calculations, and multiple-comparison adjustment are provided in Appendix J.

## Acknowledgments

S.K. is supported by Japan Society for the Promotion of Science (JSPS) KAKENHI Grant Number 22KJ1172. M.I. is supported by JSPS KAKENHI Grant Number 24H01545 and 23KJ0349. M.O. is supported by JST (Japan Science and Technology Agency) Moonshot R&D Grant Number JPMJMS2012 and JSPS Grant-in-Aid for Transformative Research Areas Grant Number 23H04834.

## Code Availability

Python code for all results is available at https://github.com/oizumi-lab/neuronal_label_matchings. The same analyses can be performed with Matlab using code at https://github.com/oizumi-lab/neuronal_label_matching_matlab.

## Data Availability

All data is openly available. The data of the freely moving individuals can be downloaded from WormWideWeb (https://wormwideweb.org/); the data of the immobilized individuals can be downloaded from Open Science Framework (https://osf.io/a64uz/).

## A Notation

| Notation | Definition |
|---|---|
| ℕ | The sets of all positive integers. |
| ℝ | The sets of all real numbers. |
| ℝ<sub>⩾0</sub> | The sets of all non-negative real numbers. |
| <sup>t</sup>*A* | The transpose of a square matrix *A*. |
| 𝟙<sub>*N*</sub> | The *N*(∈ ℕ) dimensional vector whose all elements are ones, i.e., 𝟙<sub>*N*</sub>:= <sup>t</sup>(1, ⋯ , 1) ∈ ℝ<sup>*N*</sup>. |
| ⟦*N*⟧ | The set of all positive integers equal to or less than *N*, i.e.,{1, ⋯ , *N*}. |
| Σ<sub>*N*</sub> | The set of all *N*(∈ ℕ)-dimensional histograms:<br>Σ<sub>*N*</sub>:= {<sup>t</sup>(*a*<sub>1</sub>, ⋯ , *a*<sub>*N*</sub>) ∈ ℝ<sub>⩾0</sub><sup>*N*</sup>; *a*<sub>*i*</sub> ⩾ 0, *a*<sub>1</sub> + ⋯ + *a*<sub>*N*</sub> = 1}. |
| 𝒞<sub>*p*,*q*</sub> | The set of all *couplings* between *p* ∈ Σ<sub>*m*</sub> and *q* ∈ Σ<sub>*n*</sub>, or *m*-by-*n* matrices whose<br>row- and column-wise sums are *p* and *q* respectively.<br>𝒞<sub>*p*,*q*</sub> = {Γ ∈ ℝ<sub>⩾0</sub><sup>*m*×*n*</sup>; Γ𝟙<sub>*n*</sub> = *p*, <sup>t</sup>Γ𝟙<sub>*m*</sub> = *q*}.<br>A coupling represents a joint distribution whose marginal distributions are *p* and *q*. |
| *M*<sub>:,*i*:*j*</sub> | The submatrix composed of *i*’th to *j*’th columns of a matrix *M* |
| *H*(*G*) | The entropy of a matrix *G* ∈ ℝ<sub>⩾0</sub><sup>*m*×*n*</sup>, i.e., *H*(*G*) := − ∑<sub>*i*,*j*, *G*<sub>*ij*</sub>>0</sub> *G*<sub>*ij*</sub> log *G*<sub>*ij*</sub> − *G*<sub>*ij*</sub>. |
| *δ*<sub>*x*</sub> | The discrete probability measure concentrated on *x* in a measurable space (*X*, ℬ)<br>i.e., for *A* ∈ ℬ *δ*<sub>*x*</sub>(*A*) = 1 whenever *x* ∈ *A* and 0 otherwise. |
| ℒ ⊗ *T* | The tensor–matrix multiplication, i.e., ℒ ⊗ *T* := (∑<sub>*k*,*l*</sub> ℒ<sub>*ijkl*</sub>*T*<sub>*kl*</sub>)<sub>*ij*</sub><br>(⊗ : ℝ<sup>*m*×*n*×*p*×*q*</sup> × ℝ<sup>*p*×*q*</sup> ∋ (ℒ, *T*) ↦ ℒ ⊗ *T* ∈ ℝ<sup>*m*×*n*</sup>). |

## B Supplements for GWOT

In this work, we utilize a mathematical framework called the Gromov-Wasserstein optimal transport, or GWOT for short [39, 38]. GWOT literally is a kin to the well-known optimal transport (OT) problem [53], which has seen extensive applications in versatile machine learning fields [54, 48, 55, 56, 57, 58]. In the normal OT framework, the costs of transporting distributions are given for any pair of points, and the optimization problem is a linear programming [53, 59]. On the other hand, in GWOT such transport costs are not accessible and only distances between points in the same distribution are given, making it a harder problem. The optimization problem becomes a quadratic programming [39, 38].

The idea behind GWOT (Problem 1) is as follows: consider a situation where one wants to transport a distribution whose histogram is given by *p* = (*p*_1_, *· · ·, p*_*m*_) to another distribution with histogram *q* = (*q*_1_, *· · ·, q*_*n*_) in the most effective manner. In this research, we only consider *p* and *q* to be uniform, described in Fig. 2 as the uniform size of dots. Unlike the normal *optimal transport* problem [53, 59] where the cost of transporting *p*_*i*_ to *q*_*j*_ is pre-determined for each (*i, j*) ∈ ⟦*m*⟧ *×* ⟦*n*⟧, in GWOT we consider situations where the direct cost of transporting mass from *p*_*i*_ to *q*_*j*_ is not available, but only the distances of points within the same space are. Eq. (3) tries to find Γ ∈ *C*_*p,q*_ such that the discrepancy among the distances with assignment or matching specified with Γ, whose *ij* element represents the weight that is carried from *p*_*i*_ to *q*_*j*_, defined in each space becomes the smallest. Put in another way, GWOT problem attempts to find a transport plan Γ with which nearby points in *X* also come close in *Y* and vice versa, and thus the distance structure is most well preserved. It is also known that Eq. (3) becomes a metric between the distributions *p* and *q* [32], offering a theoretical advantage of GWOT.

GWOT has been applied to many real-world systems to disclose correspondence or matching between two objects that are difficult to compare directly. Such GWOT applications include translation between two languages [54], object matching [60, 61], finding correspondence between two cell lineages [51, 52], and aligning neural representations in brains [62, 63]. The property of GWOT that spares any information of labels or correspondence in prior is called unsupervised property in some works [62, 64], which makes GWOT an upcoming promising framework in neuroscience.

The computationally efficient solutions for GWOT have been proposed in several works [38, 65, 66]. Among these, the most well-known is the one proposed in [38], where Eq. (3) is iteratively optimized using Sinkhorn projection [67].

## C Solution for GWOT & GWOT-MD

### C.1 Solution for GWOT

To solve the GWOT problem (Problem 1), we employed the entropic regularized GWOT [38], presumably the most standard way of finding an approximate solution for GWOT. In this framework, we consider the following entropy-regularized version of the cost function (3),

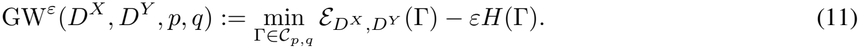

An efficient algorithm for this regularized problem, shown in Algorithm 1, was proposed in [38]. This offers an approximation to the original problem if *ε* is small enough. As can be seen, this algorithm is strikingly simple.

#### Algorithm 1

Solution for Entropic GWOT

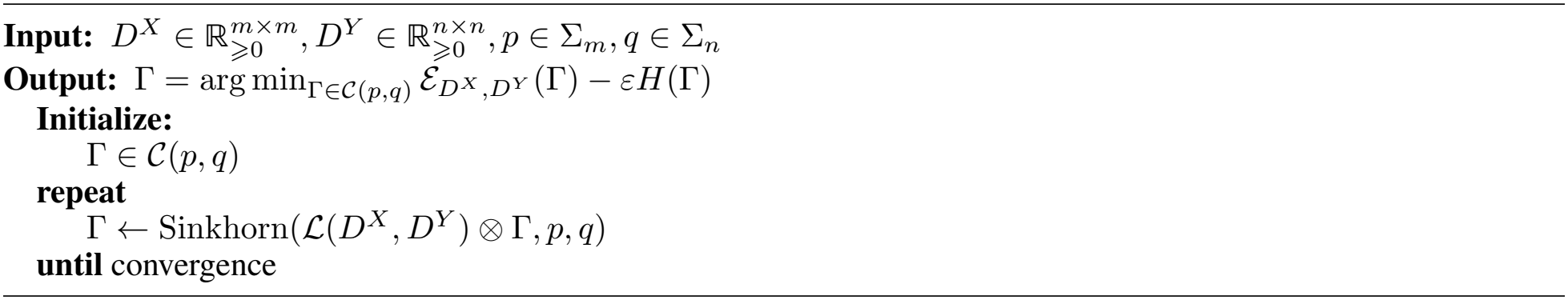

Above, we set a tensor *ℒ* ∈ ℝ^*m×n×m×n*^,

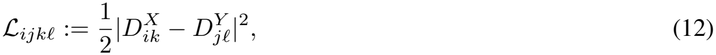

and Sinkhorn(*A, p, q*) the Sinkhorn projection of *A* ∈ ℝ^*m×n*^ onto *C*(*p, q*). The computational steps become even faster with an efficient technique to compute *ℒ(D*^*X*^, *D*^*Y*^ ) ⊗ Γ, which utilizes the decomposition

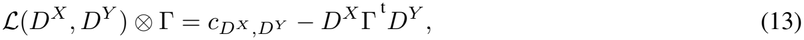

where 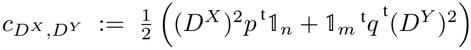 is independent of Γ (the sign “*·*^2^” represents element-wise square) [38].

### C.2 Solution for GWOT-MD

For the newly proposed GWOT-MD problem (Problem 2), we found the solution by extending the GWOT solution described above. Just as in the case for GWOT, we consider the next entropy-regularized GWOT-MD,

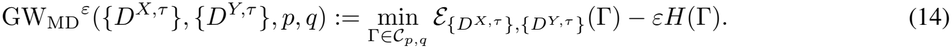

This problem can be solved by only substituting 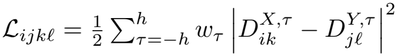 instead of (12).

#### Algorithm 2

Solution for Entropic GWOT-MD

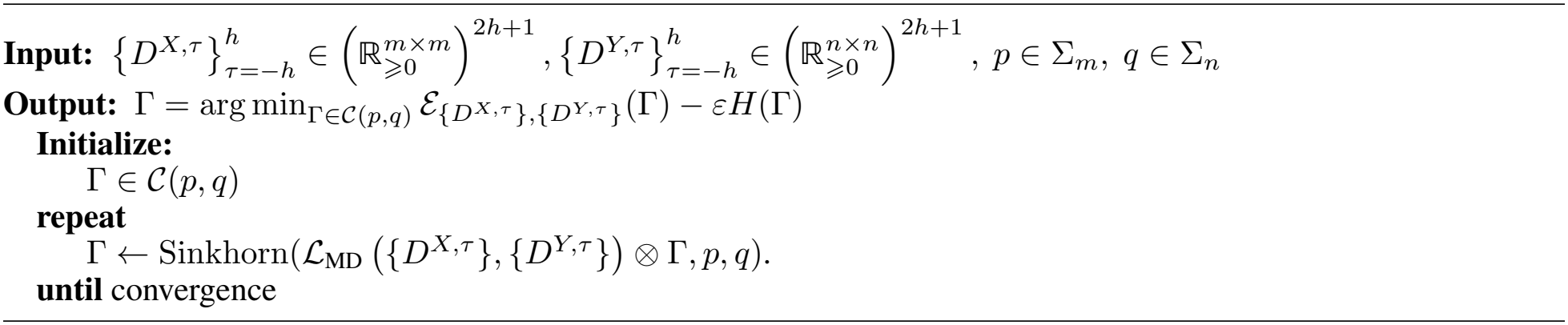

The tensor–matrix product is computed, using (13), as

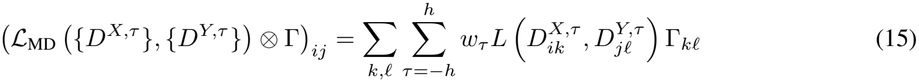

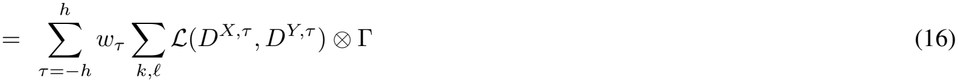

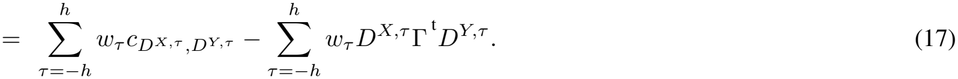

We lastly note that being a non-convex optimization problem, it is generally difficult to obtain the global minimum of the optimization problem ((6)) in GWOT-MD. To avoid obtaining local minimizers, we performed a grid search over multiple *ε* values and multiple initial values in iterations. We performed computation with 21 values of *ε*: *ε* ∈ {10^*−*4^, 10^*−*3.8^, *· · ·*, 10^*−*0.2^, 1}. For each *ε*, we took 50 initial values. From the 21 *×* 50 = 1050 values of Γ^*^ obtained, we finally chose Γ^*^ that minimizes the original cost function ((9), (10)).

## D Numbers of Neurons with Common Labels

Here, we summarize the numbers of neurons recorded in the datasets and the numbers of the common labels across all pairs. For example, Individual 3 in the freely moving dataset has a recording consisting of 134 neurons (Tab. D.1a), but only 95 neurons in these neurons are identified (Fig. D.1, left). Additionally, Individual 3 and 5 in the freely moving dataset have 65 identified neurons in common (Fig. D.1, left).

**Table D.1:** Statistics for the datasets used.

| (a) **Numbers of recorded neurons in the freely moving dataset.** |  | (b) **Numbers of recorded neurons in the immobilized dataset.** |  |
| Individual No. | Neurons | Individual No. | Neurons |
|---|---|---|---|
| 1 | 109 | 1 | 109 |
| 2 | 130 | 2 | 135 |
| 3 | 134 | 3 | 131 |
| 4 | 142 | 4 | 125 |
| 5 | 142 | 5 | 129 |
| 6 | 128 | 6 | 154 |
| 7 | 132 | 7 | 154 |
| 8 | 144 | 8 | 133 |
| 9 | 133 | 9 | 136 |
| 10 | 152 | 10 | 133 |
| 11 | 145 |  |  |
| 12 | 138 |  |  |
| 13 | 124 |  |  |
| 14 | 147 |  |  |
| 15 | 144 |  |  |
| 16 | 153 |  |  |
| 17 | 151 |  |  |
| 18 | 143 |  |  |
| 19 | 147 |  |  |
| 20 | 126 |  |  |
| 21 | 153 |  |  |

**Figure D.1:**
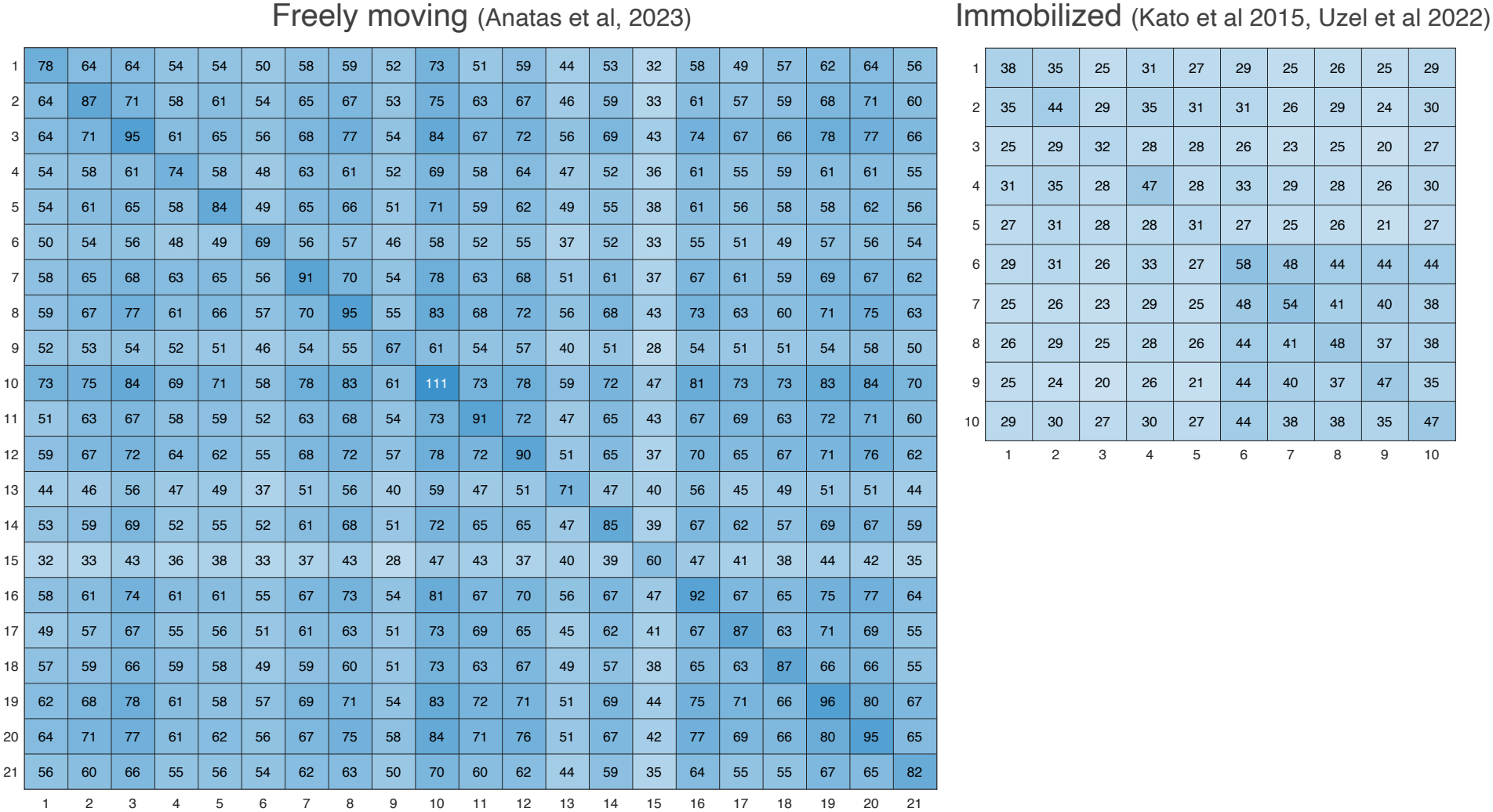
Numbers of neurons with common labels between each pair in the datasets.

## E Calculation of top-*k* ratio

In this work, we evaluated if a given matching coincides with the pre-identified labels through an index called the top-*k* matching ratio (*k* = 1, 5, 10). This index quantifies the ratio of neurons whose *k*-largest candidates in the matching matrix include the pre-identified label. The concrete procedure of calculating the top-*k* matching ratio is as follows, and is also demonstrated using an example of a matching matrix in Fig. E.1. First, given a matching matrix between a pair (e.g., Individuals A and B as in Fig. 5), we fix a neuron (*i*) with a common label in the pair (e.g., “AVEL”). Considering 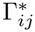 represents the weight of neuron *i* assigned to neuron *j* in the other, we examined if the *k* largest elements in the *i*’th row (i.e., {Γ_*ij*_}_*j*_) include the neuron with the same label (“AVEL”). In Fig. E.1, since the neurons with common labels are placed at the left top, we examined if the *k* largest elements in the *i*’th row include the diagonal element. If this inclusion holds, we call such a neuron a *good* neuron. We counted the number of good neurons and obtained the ratio of them by dividing by the number of neurons with common labels. We repeated the same procedure with matching matrices of all pairs.

**Figure E.1:**
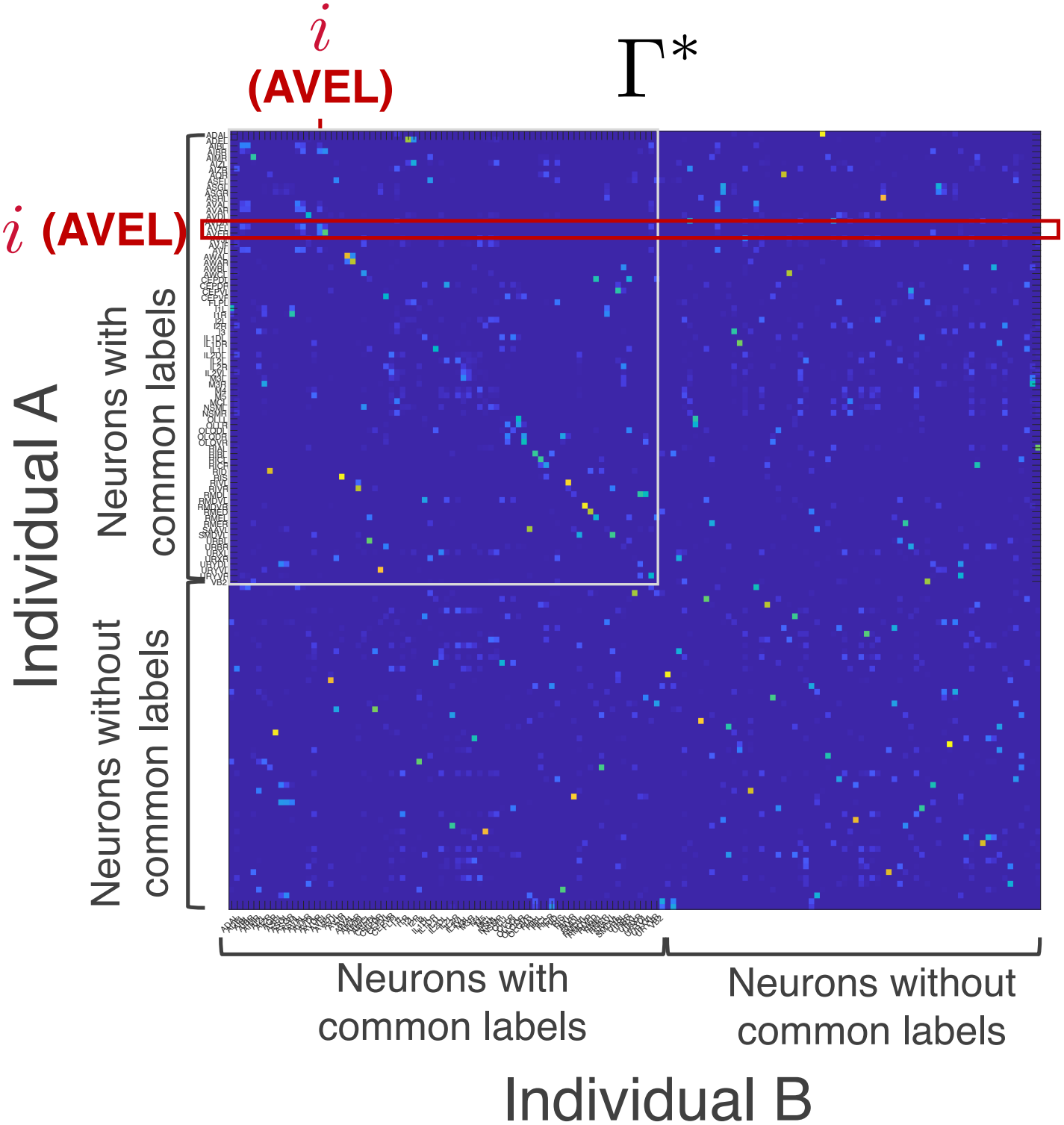
Demonstration of calculation the top-*k* ratio. We add a step-by-step explanation of the computing procedure. (I) Select the *k*-largest elements in the row marked as red. (II) Check if they include the neuron that has the corresponding label in the other individual (or the diagonal element). (III) Count such neurons in this matching matrix, and divide the number by the number of neurons with common labels to obtain the top *k* matching ratio of this matching matrix. (IV) Do the above with all matching matrices of all pairs.

## F Matching Results with Various Time Delays

In this section, we present the results of the matching ratios under the various values of *h*, the upper limit of the time delay step number considered.

### F.1 Determining the Upper Limit of the Time Delay

To choose the largest lag considered in the matching analysis, we estimated an empirical decay timescale of the high-pass-filtered neural-activity traces, which we refer to as the *forgetting lag*. Let *X* ∈ R^*d×N*^ denote the filtered traces from one recording, where *d* is the number of recorded neurons and *N* is the number of frames. We subtracted the temporal mean of each neuron,

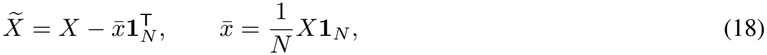

without scaling by the neurons’ standard deviations. For each non-negative lag *k* ∈ {0, …, *K*}, with *K* = 100, we computed the lagged covariance estimate

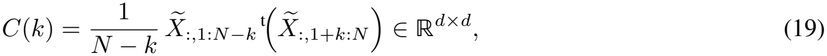

and summarized its magnitude by

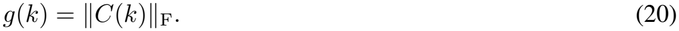

Because no variance normalization was applied, *C*(*k*) is a lagged covariance estimate rather than a correlation matrix. We operationally defined the forgetting lag as the first lag at which this magnitude fell below 1*/e* of its zero-lag value,

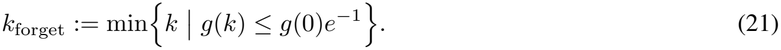

Although *g*(*k*) was not strictly monotonic in every recording, a first 1*/e* crossing was observed for every recording and was used consistently. Tables F.1 and F.2 list the resulting values. The mean *±* sample standard deviation was 25.0 *±* 12.3 frames across 21 freely moving recordings and 43.2 *±* 17.7 frames across 10 immobilized recordings. These correspond to 15.1 *±* 7.4 s and 14.0 *±* 5.8 s, respectively, after accounting for the recording-specific sampling intervals. We used maximum lags of *h* = 35 and *h* = 70, respectively, as conservative ranges for the subsequent parameter sweep.

**Table F.1:** Empirical 1*/e* lag *k*_forget_ of the centered lagged-covariance magnitude for each freely moving individual.

| Individual | 1 | 2 | 3 | 4 | 5 | 6 | 7 | 8 | 9 | 10 | 11 | 12 | 13 | 14 | 15 | 16 | 17 | 18 | 19 | 20 | 21 |
|---|---|---|---|---|---|---|---|---|---|---|---|---|---|---|---|---|---|---|---|---|---|
| *k*<sub>forget</sub> | 39 | 25 | 15 | 19 | 16 | 21 | 24 | 35 | 14 | 30 | 21 | 29 | 17 | 14 | 14 | 8 | 33 | 62 | 32 | 39 | 19 |

**Table F.2:** Empirical 1*/e* lag *k*_forget_ of the centered lagged-covariance magnitude for each immobilized individual.

| Individual | 1 | 2 | 3 | 4 | 5 | 6 | 7 | 8 | 9 | 10 |
|---|---|---|---|---|---|---|---|---|---|---|
| *k*<sub>forget</sub> | 39 | 43 | 25 | 40 | 29 | 37 | 44 | 39 | 90 | 46 |

## G Top-*k* Matching Ratios with Various Time Delays

Here we show Figs. G.1 and G.2, demonstrating the matching ratios over the maximum-lag ranges selected using the decay-timescale diagnostic above.

**Figure G.1:**
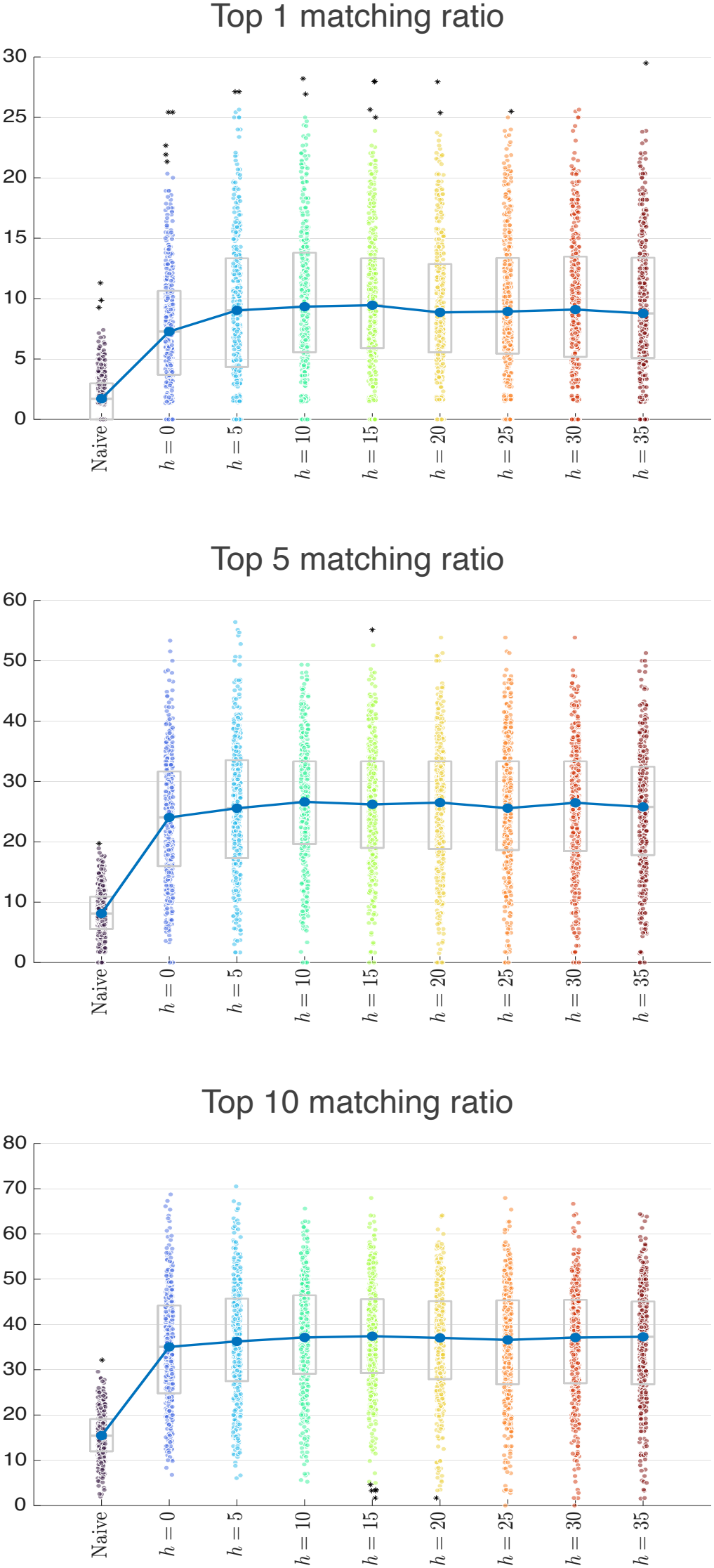
Top-1 matching ratios of the freely moving individuals. Top-1 matching ratios of all 420 pairs (between 21 individuals) are plotted under *h* = 0, 5, *· · ·*, 35.

**Figure G.2:**
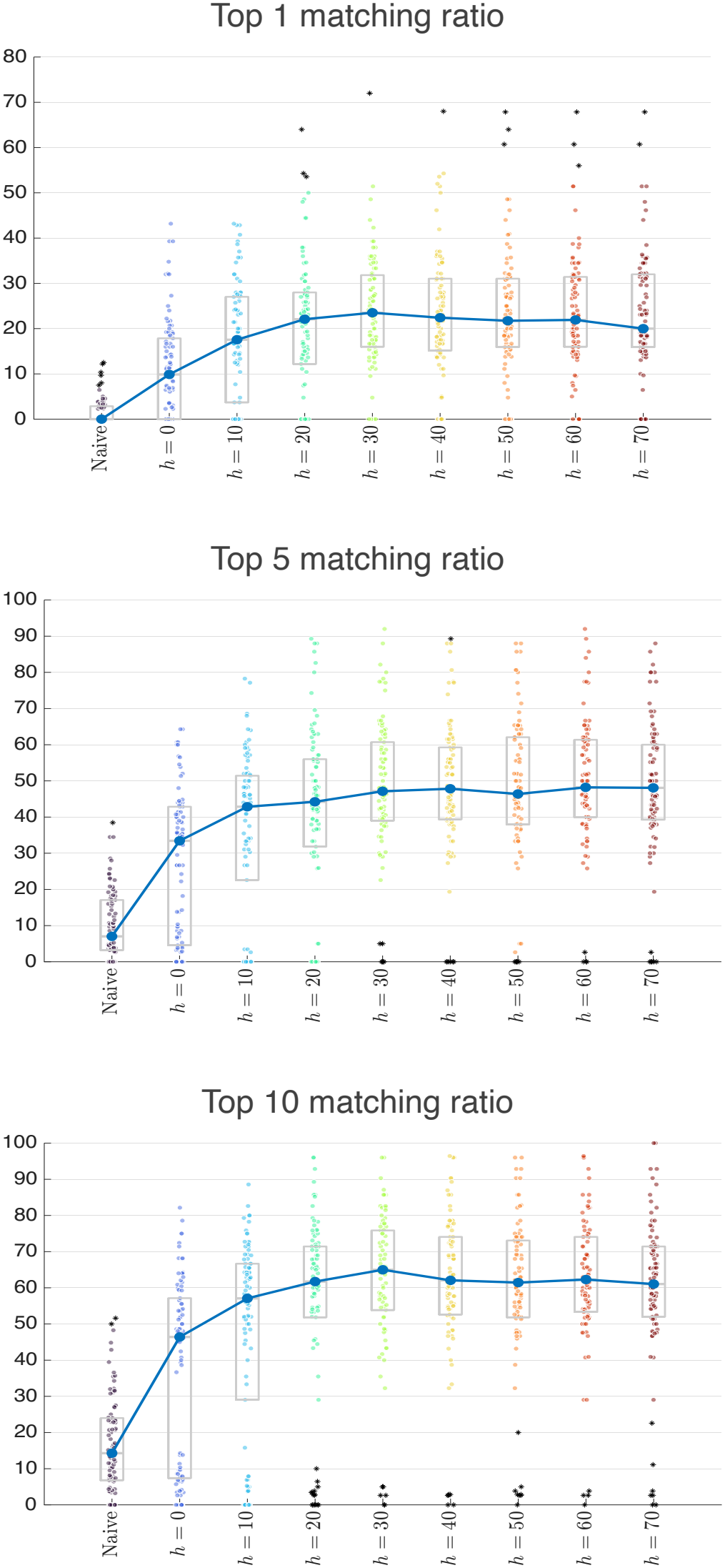
Top-1 matching ratios of the immobilized individuals. Top-1 matching ratios of all 90 pairs (between 10 individuals) plotted under *h* = 0, 10, *· · ·*, 70.

## H Details of the “majority vote”

In this section, we explain how we converted our pairwise matching results into neuron identification through what we call the “majority vote” technique. In a nutshell, we identified neuron IDs based on the majority vote results made by pre-determined teacher worms.

Prior to the “voting” procedure, we determined the number of individuals whose labels are available to us. We referred to a recent study [11], where the authors trained an automated neuronal identification model with 10 training individuals. To make the comparison between our results and the results in [11] reasonable, we first picked out 9 training individuals, whose labels we utilized to identify neuron labels. The number 9 was chosen because, out of the 10 immobilized individuals, at least one individual must be held out as a test individual (whose labels are not used during training) in order to evaluate identification accuracy; hence 9 is the largest training set we can form and the closest to the 10 training individuals used in [11]. Note that the time delay *h* is separately tuned within the training set by leave-one-out, as described below, and is not what the held-out test individual is used for. The remaining 12 (= 21 *−* 9) and 1 (= 10 *−* 9) individuals, in the freely moving or immobilized datasets, respectively, are called the test individuals.

We first determined the best hyperparameter for time delay, *h*, using matching results and the labels of the training individuals. We selected *h* from {0, 5, *· · ·*, 35} for the freely moving individuals, and from {0, 10, *· · ·*, 70} for the immobilized individuals, so that the time delays in seconds are approximately equal. For each *h* value, we performed leave-one-out label identification using the training individuals; i.e., we picked one individual from the training set and identified its labels using the labels of the other 8 individuals, and repeated this for all individuals. We then select the value of *h* that showed the best identification result. Under this *h*, we tested to what extent we could identify neuron labels of test individuals using the labels of the 9 training individuals.

How did we identify a neuron label with the labels of training individuals based on the matching results? To identify the label of a neuron *x* in an individual *i*, we first drew *v*(∈ ℕ) most matched neurons from the matching between *i* and each of the other individuals. We next examined if the *k* most frequent neurons in the list of the most matched neurons included the pre-identified label. If the pre-identified label of *x* is in these *k* labels, *x* is called a *correctly elected* label. We then computed the ratio of the correctly elected neurons, using all neuron labels and individuals. See Fig. H.1 for additional explanations.

We randomly took 1, 000 combinations of 9 training individuals out of all 21 freely moving individuals, since the number of all possible combinations is impermissibly large: 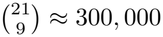. We took all 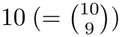 combinations of 9 individuals out of all 10 immobilized individuals.

We counted for each individual the number of correctly elected labels and calculated the percentage of them. Under *v* = 5 and *k* = 5, the ratio of correctly elected neurons was 46% in the freely moving individuals. The ratio was even larger in the immobilized individuals, hitting as high as 57%. These rather large values demonstrate the efficacy of our framework. We here presented results under *v* = 5 and *k* = 5 as an example, but changing *v* = 10 yielded similar results. We show the results under *v* = 1, 5, 10 and *k* = 1, 3, 5 in Appendix Figs H.2 and H.3.

**Figure H.1:**
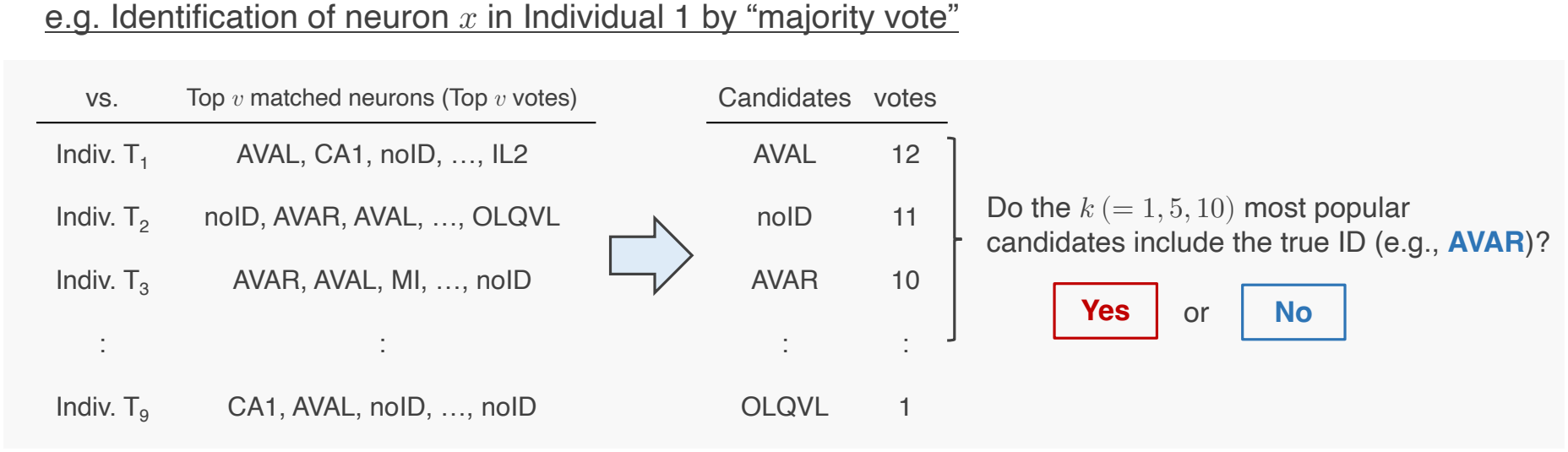
“The majority vote”. This figure describes the identification process by the “majority vote” for a neuron named *x* of an individual (called Individual 1) as an example. *x* has its pre-identified neuron label (e.g., “AVAR”) but we do not use this information at this point. To identify *x*, we take nine individuals {*T*_1_, *· · ·, T*_9_}, whose labels are available. Below we provide a step-by-step explanation. Step 1) We take the *v*-largest neurons from each of the matching matrices between Individual 1 and the nine individuals, or, we let the nine individuals cast *v* “votes” for the possible labels of *x* (leftmost table). *v* is a predetermined integer, which we set in this work *v* = 1, 5, 10. Step 2) We sum up how many times a label appeared in the table and arrange them in descending order, which yields a list of candidate labels for *x* (middle table). This list can include neurons without labels, denoted by “noID” in the figure. Step 3) We take the *k*-largest appearing candidates from the list and check if these candidates include the pre-identified label. We excluded “noID” from the *k*-largest candidates. If the *k*-largest candidates include the labels with zero votes, we excluded that label as well from the candidates. In this example, the pre-identified label, “AVAR”, is the third candidate. Hence this neuron is *correctly elected* under *k* = 5 or more, but is not under *k* = 1. Step 4) We performed the same procedure for all labeled neurons in an individual and computed the percentage of the correctly elected neurons. We then carried out this procedure with all individuals in the dataset.

**Figure H.2:**
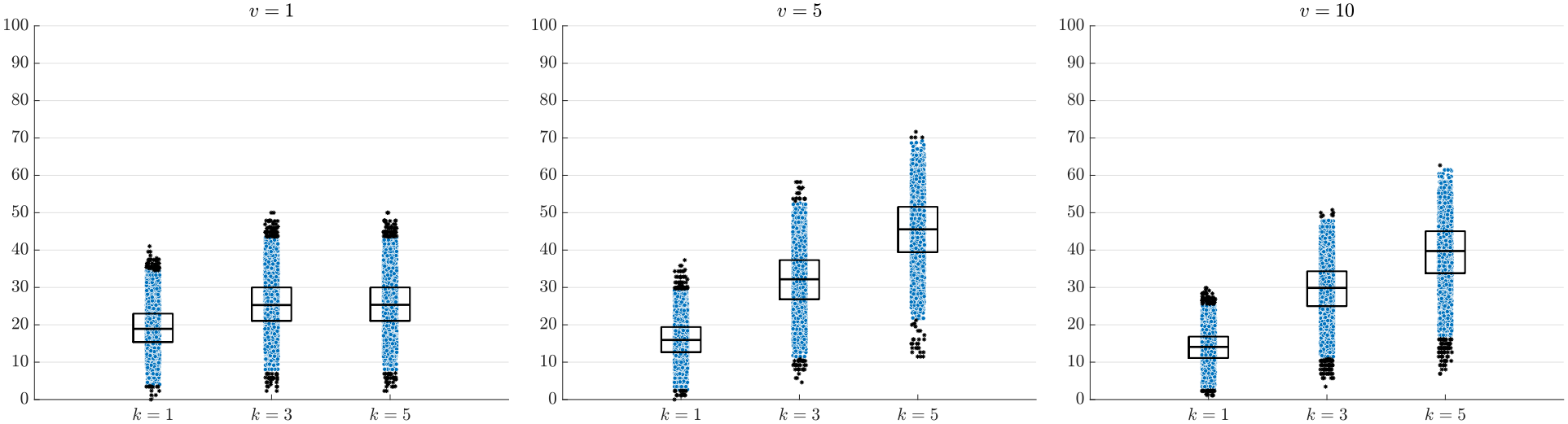
Percentages of “correctly elected” neurons in the majority vote procedure under various *v* and *k* values in the freely moving individuals.

**Figure H.3:**
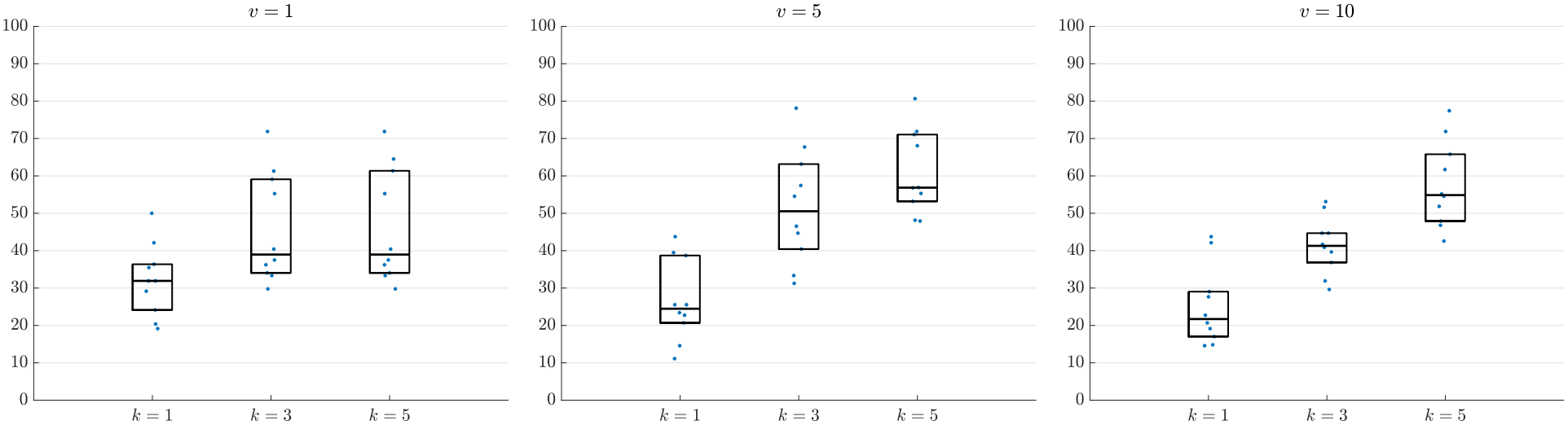
Percentages of “correctly elected” neurons in the majority vote procedure under various *v* and *k* values in the immobilized individuals.

## I Statistical comparisons for pairwise matching

For each pair of methods in Fig. 3, we used a two-sided exact Wilcoxon signed-rank test to compare the mean top-*k* matching ratios obtained for the same worms at each *k* (1, 5, or 10). All-zero differences were assigned *p* = 1. Holm adjustment was applied to each family of nine tests, separately for each dataset and for cross- and within-individual matching. Averaging prevents counting repeated tasks from the same source as separate individuals, but shared target worms can still induce dependence between source-level averages; this is a limitation of the inference. Table I.1 reports all comparisons. The box ranges in Fig. 3 show task-level interquartile ranges, not confidence intervals for method differences.

**Table I.1:** Unadjusted and Holm-adjusted *p* values for the method comparisons in Fig. 3. FM: freely moving (21 worms); IM: immobilized (10 worms). Different and Within denote cross- and within-individual matching. Each dataset and setting has one family of nine tests. These values describe method comparisons, not the magnitude of the improvement.

| Dataset | Setting | Comparison | *k* | Raw *p* | Holm *p* |
|---|---|---|---|---|---|
| FM | Different | Naive vs GWOT | 1 | 9.537 × 10<sup>−7</sup> | 8.583 × 10<sup>−6</sup> |
| FM | Different | Naive vs GWOT | 5 | 9.537 × 10<sup>−7</sup> | 8.583 × 10<sup>−6</sup> |
| FM | Different | Naive vs GWOT | 10 | 9.537 × 10<sup>−7</sup> | 8.583 × 10<sup>−6</sup> |
| FM | Different | Naive vs GWOT-MD | 1 | 9.537 × 10<sup>−7</sup> | 8.583 × 10<sup>−6</sup> |
| FM | Different | Naive vs GWOT-MD | 5 | 9.537 × 10<sup>−7</sup> | 8.583 × 10<sup>−6</sup> |
| FM | Different | Naive vs GWOT-MD | 10 | 9.537 × 10<sup>−7</sup> | 8.583 × 10<sup>−6</sup> |
| FM | Different | GWOT vs GWOT-MD | 1 | 9.537 × 10<sup>−7</sup> | 8.583 × 10<sup>−6</sup> |
| FM | Different | GWOT vs GWOT-MD | 5 | 1.974 × 10<sup>−4</sup> | 3.948 × 10<sup>−4</sup> |
| FM | Different | GWOT vs GWOT-MD | 10 | 0.0010 | 0.0010 |
| FM | Within | Naive vs GWOT | 1 | 9.537 × 10<sup>−7</sup> | 8.583 × 10<sup>−6</sup> |
| FM | Within | Naive vs GWOT | 5 | 9.537 × 10<sup>−7</sup> | 8.583 × 10<sup>−6</sup> |
| FM | Within | Naive vs GWOT | 10 | 9.537 × 10<sup>−7</sup> | 8.583 × 10<sup>−6</sup> |
| FM | Within | Naive vs GWOT-MD | 1 | 9.537 × 10<sup>−7</sup> | 8.583 × 10<sup>−6</sup> |
| FM | Within | Naive vs GWOT-MD | 5 | 9.537 × 10<sup>−7</sup> | 8.583 × 10<sup>−6</sup> |
| FM | Within | Naive vs GWOT-MD | 10 | 9.537 × 10<sup>−7</sup> | 8.583 × 10<sup>−6</sup> |
| FM | Within | GWOT vs GWOT-MD | 1 | 0.3737 | 1.0000 |
| FM | Within | GWOT vs GWOT-MD | 5 | 0.8721 | 1.0000 |
| FM | Within | GWOT vs GWOT-MD | 10 | 0.5257 | 1.0000 |
| IM | Different | Naive vs GWOT | 1 | 0.0020 | 0.0176 |
| IM | Different | Naive vs GWOT | 5 | 0.0020 | 0.0176 |
| IM | Different | Naive vs GWOT | 10 | 0.0020 | 0.0176 |
| IM | Different | Naive vs GWOT-MD | 1 | 0.0020 | 0.0176 |
| IM | Different | Naive vs GWOT-MD | 5 | 0.0020 | 0.0176 |
| IM | Different | Naive vs GWOT-MD | 10 | 0.0020 | 0.0176 |
| IM | Different | GWOT vs GWOT-MD | 1 | 0.0020 | 0.0176 |
| IM | Different | GWOT vs GWOT-MD | 5 | 0.0020 | 0.0176 |
| IM | Different | GWOT vs GWOT-MD | 10 | 0.0020 | 0.0176 |
| IM | Within | Naive vs GWOT | 1 | 0.0020 | 0.0176 |
| IM | Within | Naive vs GWOT | 5 | 0.0020 | 0.0176 |
| IM | Within | Naive vs GWOT | 10 | 0.0020 | 0.0176 |
| IM | Within | Naive vs GWOT-MD | 1 | 0.0020 | 0.0176 |
| IM | Within | Naive vs GWOT-MD | 5 | 0.0020 | 0.0176 |
| IM | Within | Naive vs GWOT-MD | 10 | 0.0020 | 0.0176 |
| IM | Within | GWOT vs GWOT-MD | 1 | 0.0059 | 0.0176 |
| IM | Within | GWOT vs GWOT-MD | 5 | 0.0039 | 0.0176 |
| IM | Within | GWOT vs GWOT-MD | 10 | 0.0273 | 0.0273 |

## J Functional-group label-permutation test

We evaluated functional-group correspondence using an operational grouping derived from the companion cell-list annotations of [45]. For each entry in the official neuron-label list, the group was defined by the unique combination of three annotated fields: cell type, cell category, and sensillum or modality. The source tables contained sex-shared, hermaphrodite-specific, male-specific, and pharyngeal entries. After mapping these annotations to the project’s list of 397 official labels, the resulting mapping contained 22 nonempty operational groups. This grouping is an analysis-specific taxonomy derived from the Cook et al. annotations, rather than a uniform partition proposed directly in that study, and its group sizes and levels of functional specificity are not uniform. Four labels that were not recovered by the automatic mapping were retained using the pre-existing curated assignments in the analysis code (DX4 and EF4 to group 14; PVS and PVU to group 36). None of these four labels appeared in the permutation pool of either evaluated dataset, so these curated assignments did not affect the reported statistics or null distributions.

The test reused the saved coupling matrices for the paper conditions and did not rerun the GWOT optimization. For the freely moving dataset, we evaluated 21 worms and 21 *×* 20 = 420 directed matching tasks under GWOT (*h* = 0) and GWOT-MD (*h* = 10). For the combined immobilized dataset, we evaluated 10 worms and 10 *×* 9 = 90 directed tasks under GWOT (*h* = 0) and GWOT-MD (*h* = 20). Each method was evaluated at *k* ∈ {1, 5, 10}. Every saved coupling was oriented with source neurons as rows and target neurons as columns. Entries below 10^*−*8^ were excluded before ranking, and the Top-10 target predictions were cached. Only source neurons whose official label was identified in both the source and target worms contributed to the accuracy. Predictions corresponding to unlabeled target neurons, as well as candidates excluded by the coupling cutoff, could not satisfy the functional-group criterion.

Let *g* denote a complete assignment from official neuron labels to operational groups. For a directed task from source worm *s* to target worm *t*, let *C*_*st*_ be the set of official labels identified in both worms. For label *l* ∈ *C*_*st*_, let 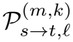 be the set of up to *k* labeled target predictions under method *m*. We defined the directional functional-group accuracy as

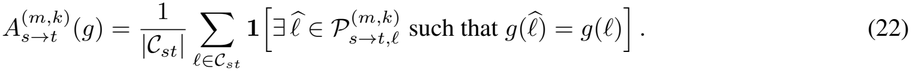

An exact-label prediction is included in this definition because it necessarily has the same group ID as the true target label.

We aggregated the directed accuracies in two stages. For a dataset containing *N* worms, we first averaged all outgoing target tasks within each source worm,

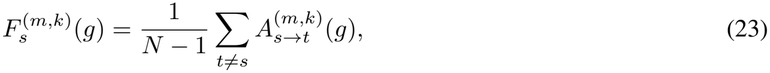

and then averaged the source-worm values with equal weight,

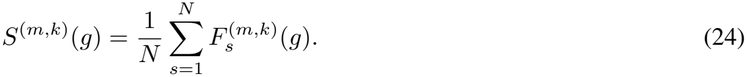

This procedure first converts each directed task to an accuracy before averaging, so tasks containing more commonly labeled neurons do not receive greater weight in the dataset statistic. The permutation test uses this single dataset-level statistic for each shared group assignment; it does not use the 420 or 90 tasks as independent biological replicates.

For each dataset, the permutation pool consisted of official labels identified in at least one evaluated worm: 155 labels for the freely moving dataset and 83 labels for the immobilized dataset. For each null draw *b*, we randomly permuted the observed vector of group IDs among labels in this pool. This procedure exactly preserved the group-size multiset within the pool and left group assignments for labels that never appeared in the dataset unchanged. The same permutation row was used for all six combinations of method and Top-*k* within a dataset. The saved couplings, Top-*k* predictions, label-availability pattern, and directed-task structure were fixed across all draws.

We generated *B* = 10,000 permutations with master seed 20260808. We used NumPy’s SeedSequence to spawn dataset-specific random streams in the fixed order freely moving and immobilized, and used the PCG64 bit generator for the sequential permutations. For the observed grouping *g*_obs_ and permuted groupings *g*_*b*_, we evaluated the one-sided alternative of functional-group enrichment using the inclusive upper-tail statistic

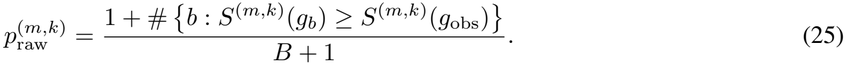

Comparisons used the full-precision statistics and included ties. The plus-one correction gives a minimum attainable raw *p* value of 1*/*(*B* + 1) = 1*/*10001 *≈* 0.000100. We applied Holm’s adjustment [68] to the six raw *p* values from GWOT and GWOT-MD at top-1, top-5, and top-10, separately within each dataset. For a family of *M* tests, let *p*_(1)_ ≤ *· · ·* ≤ *p*_(*M*)_ denote the ordered raw *p* values. The adjusted value for rank *i* is

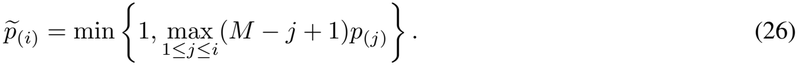

The adjusted values are then returned to the original order of the tests. Here *M* = 6, including both methods regardless of which method is emphasized in the main text. Given valid raw *p* values, this procedure controls the family-wise error rate without requiring independence among tests; the families used here do not provide a single correction across both datasets or the entire paper. We report unadjusted and adjusted *p* values alongside the observed differences (Table J.1). Accuracy is reported in percent. Effect sizes are the observed statistic minus the median null statistic, reported in percentage points; the central null range is given by the 2.5th and 97.5th percentiles and is not a confidence interval for population accuracy. The primary null preserved group sizes among appearing labels but did not stratify permutations by the frequency with which each label appeared across worms.

**Table J.1:**
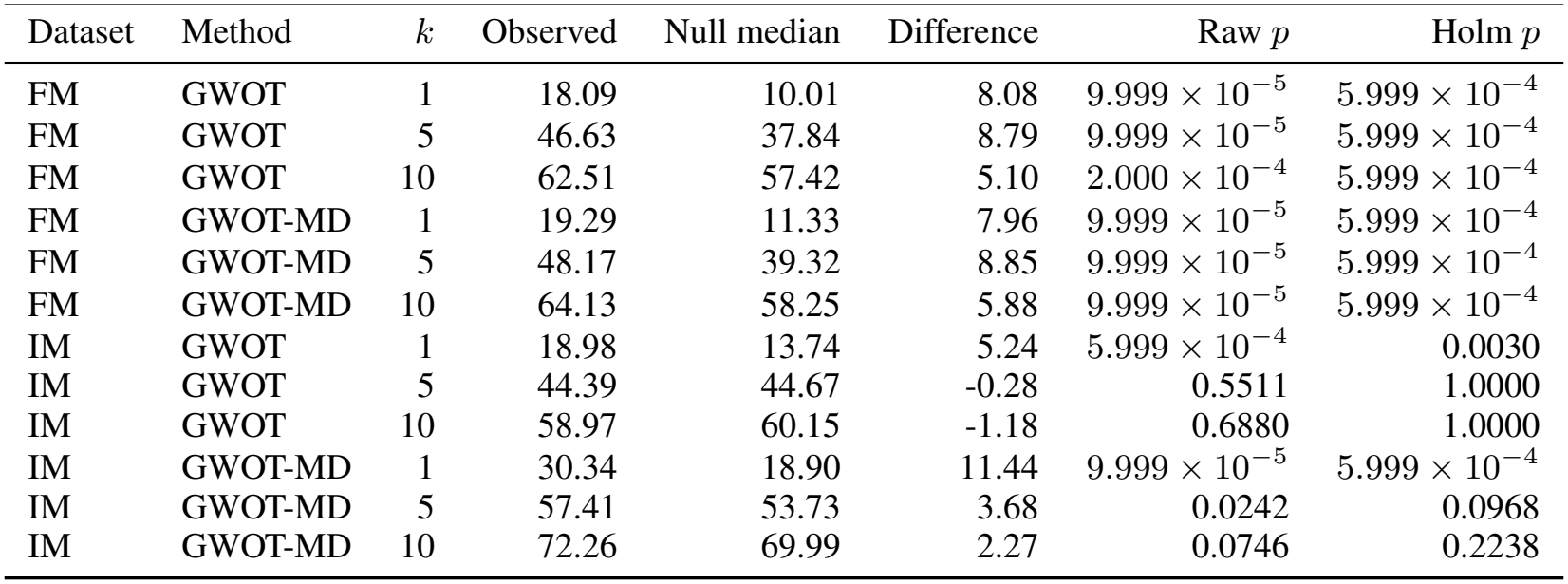
Functional-group matching accuracy and permutation results for both methods. FM: freely moving; IM: immobilized. Observed dataset means and null medians are percentages; the difference is in percentage points. Raw *p* values use 10,000 shared permutations, and Holm adjustment covers six conditions within each dataset. The table retains all conditions, including GWOT and the higher-*k* immobilized results.

**Figure J.1:**
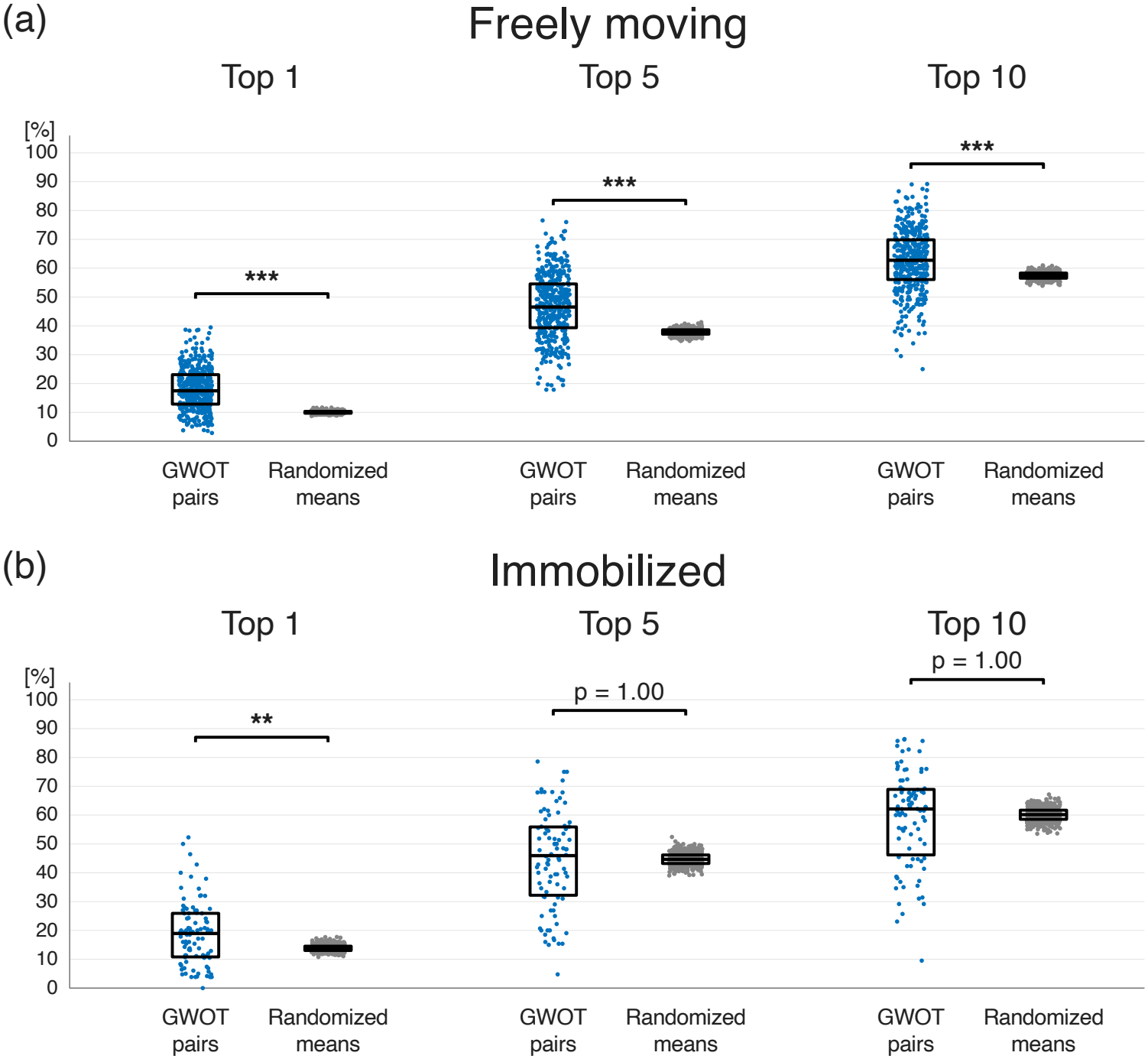
Functional-group matching with GWOT. Top-1, top-5, and top-10 matching ratios for GWOT in freely moving (a) and immobilized (b) recordings. Blue points represent directed individual pairs; gray points represent randomized dataset means. Boxes, display sampling, significance annotations, and the permutation test follow the definitions in the main Fig. 4. Holm adjustment includes both GWOT and GWOT-MD and all three top-*k* levels within each dataset. Observed dataset means and exact *p* values are reported in Table J.1.

## K Easy- and Hard-to-match Neurons

**Figure K.1:**
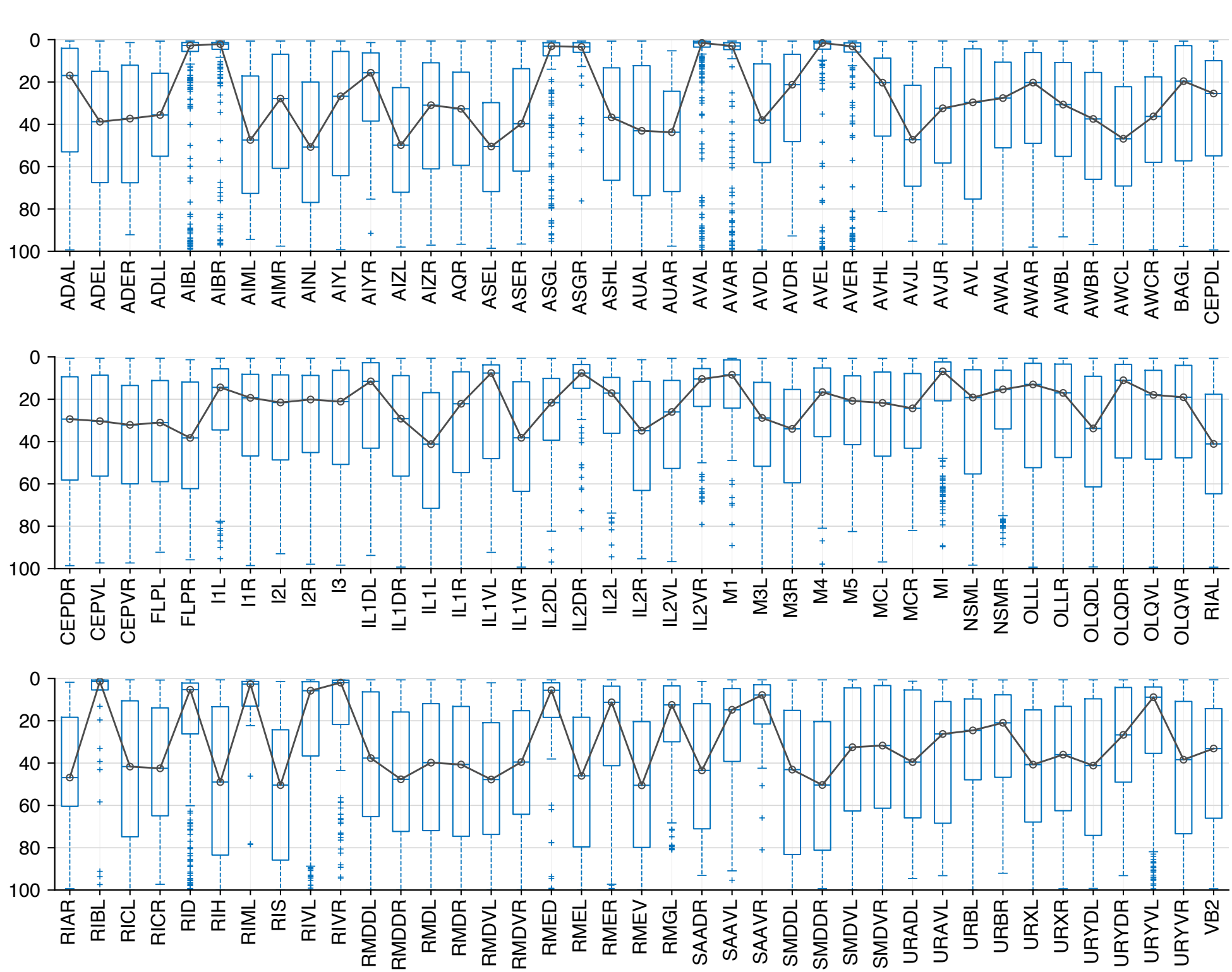
Normalized matching ranks for each neuron in the freely moving recordings. Each rank is the position of the same-label target after sorting the matching weights in descending order, divided by the number of target neurons and expressed as a percentage; lower values indicate better matching. Boxes pool eligible directed recording pairs at *h* = 10. Neuron labels continue from left to right and then from top to bottom across rows.

Here, we provide additional details on how we defined easy- and hard-to-match neurons; the corresponding results are reported in Table 2. For each pre-identified source neuron *i*, we ranked the target neurons in descending order of the entries 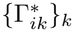 in the corresponding row of the matching matrix Γ^*^. If target neuron *j* had the same pre-identified label as source neuron *i*, we recorded the rank of 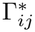 and divided it by the total number of target neurons, expressing the result as a percentage. Lower normalized ranks therefore indicate better matching. For each neuron label, we pooled the normalized ranks over all directed individual pairs in which that label was present in both recordings. The resulting distributions are shown as box plots in Figs. K.1 and K.2.

We included labels observed in at least 6 of the 21 freely moving recordings and at least 3 of the 10 immobilized recordings. For the cross-dataset comparison in Table 2, we retained only labels meeting the corresponding appearance criterion in both datasets. A neuron was classified as easy to match when its median normalized rank was below 10% and as hard to match when the median was above 40%; labels with medians at or between these thresholds were treated as neutral.

**Figure K.2:**
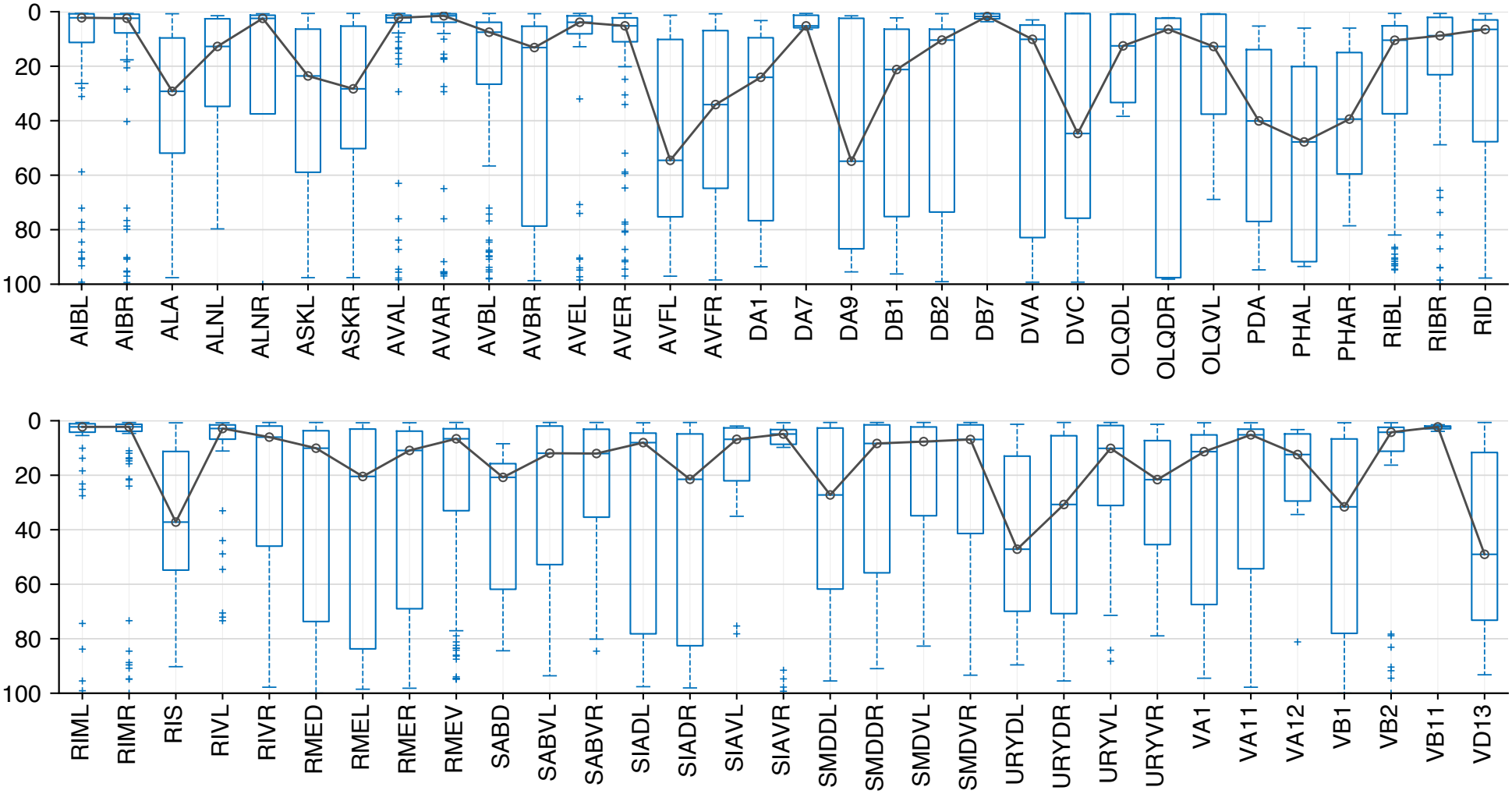
Normalized matching ranks for each neuron in the immobilized recordings. Each rank is the position of the same-label target after sorting the matching weights in descending order, divided by the number of target neurons and expressed as a percentage; lower values indicate better matching. Boxes pool eligible directed recording pairs at *h* = 20. Neuron labels continue from left to right and then from top to bottom across rows.

## L Naïve Control Matching Method: Spike Count Matching

Here, we explain the naïve matching, performed as a control study for GWOT-MD. We performed this analysis as it serves as a naïve and simple workflow to examine unsupervised neuronal matching. We performed matching based on spike counts —in other words, matching based on the number of fluctuations, or up-and-downs, that the time series of a neuron makes within a given time range. This roughly corresponds to matching neurons based on the extent of their activity. Technically, the neural activity of *C. elegans* does not show spikes in a conventional sense because *C. elegans* does not have the voltage-gated sodium channels in its membranes. Thus, the word “spike counts” may be misleading, but we nevertheless adopted this term for understandability. We quantified the frequency of up-and-downs of time series data in the following way:

1. Apply smoothing to detrended time series.
2. Normalize the time series so that the maximal and the minimal values take 0 and 1, respectively.
3. Count the upcrossing number (which is defined below) over a range [*a, b*], where (*a, b*) ∈ [0, 1]^2^ and *a < b*. Here, we empirically chose *a* = 0.3 and *b* = 0.7.

The upcrossing number (UN) is the number of times that the time series passes upwards over some range. For example, the UN in an example trajectory given in Fig. L.1 is three, as the trajectory passes upwards over the range [*a, b*] three times.

To match neurons according to fluctuations they present in time series, we naïvely matched neurons grounded on UN in descending order. There can be more than one neuron with the same UN value (e.g., 10 neurons with UN=1 in the same individual). Therefore, we create a matrix 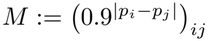, where *p*_*i*_ is the rank of the UN value of neuron *i* out of all neurons in the individual. An example of this matrix is shown in Fig. L.2. The top-*k* matching ratio was calculated in the same way as a matching matrix in GWOT.

**Figure L.1:**
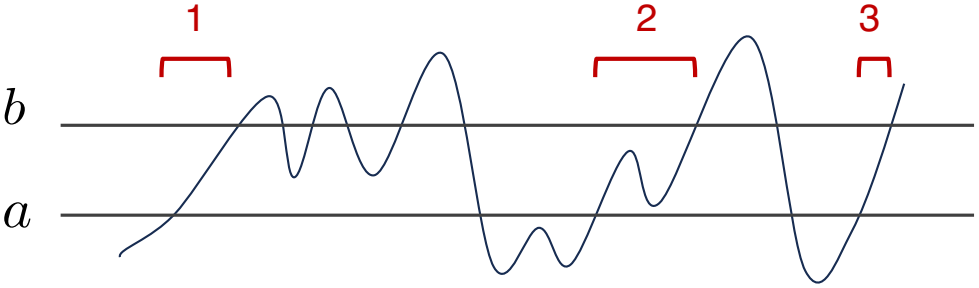
Example trajectory. The numbers indicate upcrossing counts.

**Figure L.2:**
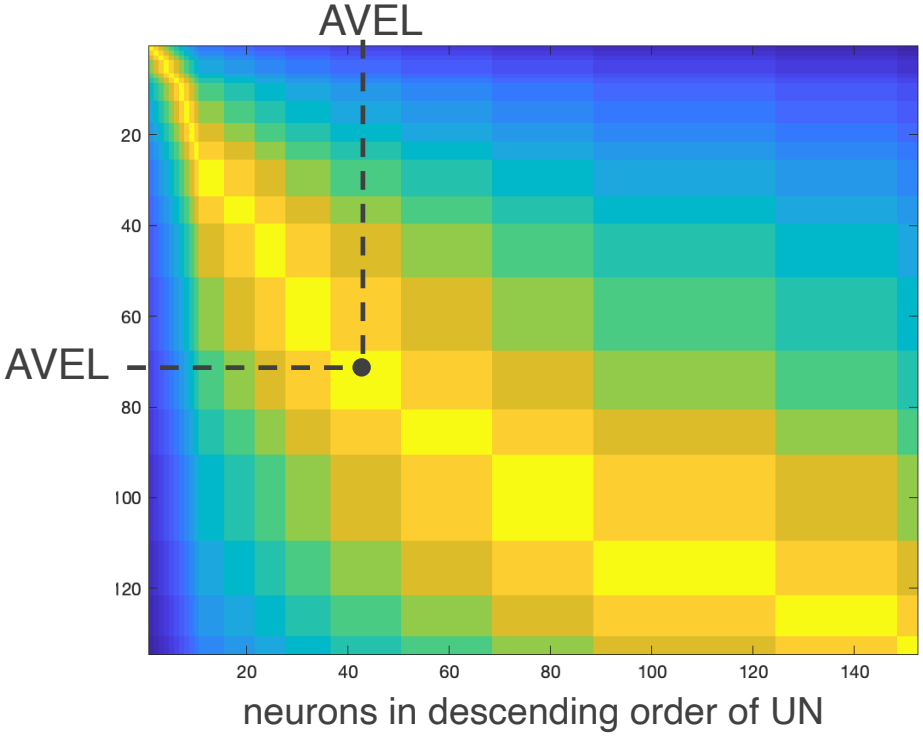
Example of matching matrix in spike count matching.

